# Patient-specific digital brain twins support the therapeutic potential of psilocybin in disorders of consciousness

**DOI:** 10.64898/2026.12.15.774331

**Authors:** Borjan Milinkovic, Naji L.N. Alnagger, Aurore Thibaut, Olivia Gosseries, Johannes G. Ramaekers, Steven Laureys, Jitka Annen, Alain Destexhe

## Abstract

Disorders of consciousness can conceal preserved awareness behind unresponsiveness, yet no preclinical procedure identifies patients likely to benefit from emerging neurological treatments. Here we simulated psilocybin in digital twins of 179 individuals (51 unresponsive wakefulness syndrome, UWS; 75 minimally conscious, MCS; 18 emerged, EMCS; 35 controls), integrating individual connectomes, PET-derived 5-HT_2*A*_ receptor distributions and occupancy-dependent modulation of neuronal potassium conductance, with simulated transcranial magnetic stimulation to probe responsiveness. Without fitting to the perturbational complexity index (PCI), the twins quantitatively recapitulated empirical PCI across clinical populations. Simulated psilocybin raised PCI most in MCS (ΔPCI=0.106; UWS 0.040, EMCS 0.015, controls 0.003). Responsiveness varied: 38/75 MCS but 3/51 UWS twins gained over 0.10, and greater structural damage predicted smaller PCI gains (ρ=-0.55, −0.48). Two of seven UWS patients with evidence suggestive of covert consciousness were among the three strongest responders. This framework offers a virtual screening platform to inform personalised therapeutic decision-making.

---

Disorders of consciousness (DoC) following severe brain injury represent one of the most challenging conditions in neurological medicine, with limited therapeutic options and considerable uncertainty regarding the potential for recovery ^1^. Behavioural assessments distinguish patients in unresponsive wakefulness syndrome (UWS), characterised by wakefulness without behavioural evidence of awareness ^2^, from those in a minimally conscious state (MCS), exhibiting minimal but definite signs of awareness, and those who have emerged from MCS (EMCS) through recovery of functional communication or object use ^3^. MCS is further subdivided into MCS− and MCS+, with the latter characterised by the recovery of language-related behaviours, such as command-following, intelligible verbalisation or intentional communication ^4^. Yet these diagnostic categories encompass substantial heterogeneity in residual brain function. A recent multicentre investigation found evidence of cognitive motor dissociation (CMD), manifested as covert command-following, in 25% of patients without observable behavioural responses to commands ^5^, demonstrating that unresponsiveness can conceal preserved cognitive capacities. Beyond the challenge of detecting consciousness, a pressing clinical question is whether impaired brain function can be therapeutically enhanced and, critically, which patients stand to benefit. Despite emerging pharmacological interventions, there remains a lack of established preclinical screening platforms for assessing individual therapeutic susceptibility in this population.

In neuroscience, clinical research into psychedelic action has raised the possibility of extending its therapeutic applications beyond psychiatry to neurological disorders characterised by impaired consciousness: establishing it as the frontier of neurotherapeutics ^6–9^. Psilocybin, in particular, has been proposed as a candidate treatment for DoC owing to its capacity to increase the diversity of spontaneous brain activity ^10,11^. This proposition has recently progressed towards clinical investigation: The first reported administration of psilocybin to a patient with MCS revealed increased electrophysiological complexity, although improvements in consciousness were not established by standardised behavioural assessments ^12^. More recently, a prospective dose-escalation study has been designed to investigate psilocybin alongside apomorphine in patients with acute brain injury ^13^; the results of which are currently under review. These developments stress the need for an understanding of psychedelic action at the biophysical level in injured brains and, for tools capable of assessing interindividual variability ahead of clinical intervention.

A compelling biophysiological rationale for psychedelic intervention arises from evidence that impaired consciousness need not result exclusively from the loss of neural tissue through structural damage. Transcranial magnetic stimulation combined with electroencephalography (TMS–EEG) has revealed that anatomically preserved cortical tissue can exhibit pathological, sleep-like slow waves accompanied by transient neuronal silence, or OFF periods, which interrupt causal neuronal interactions and constrain the emergence of complex, distributed cortical responses ^14–16^. Further, small controlled focal lesions suggesting that slow waves diffuse from perilesional regions towards long-range targets brainwide ^17^, whilst their attenuation, in contrast, has been associated with clinical improvement ^18^. These findings suggest that structural injury can impose a potentially reversible electrophysiological constraint on surviving neuronal circuits. The perturbational complexity index (PCI), which quantifies the spatiotemporal complexity of TMS-evoked cortical activity, provides a behaviour-independent measure of this functional capacity and has demonstrated clinical utility in stratifying the consciousness level in patients with DoC ^19–21^. Whether psychedelics can alleviate these pathological dynamical degradations and enhance perturbational complexity despite structural injury remains unknown.

Patient-specific digital twins and virtual trials enable computational investigation of therapeutic interventions while accounting for individual variability without the need for direct intervention ^22–24^. This is particularly valuable in DoC given the ethical constraints on clinical experimentation and the patients’ heterogeneity of brain injury. The utility of a digital twin as a preclinical screening process depends on its capacity to represent both the pathophysiology of the condition and the biophysics of the proposed intervention. In DoC, cortical OFF periods can arise through the interplay between activity-dependent neuronal adaptation which reduces excitability ^25–27^; motivating a framework explicitly integrating pathological neuronal dynamics with individual structural brain injury.

Computational work have already established the potential of virtual pharmacological interventions in DoC. Using structural connectomes from healthy individuals, Mindlin et al. ^28^ demonstrated that receptor-informed pharmacological modulation could shift fitted pathological brain dynamics towards functional configurations associated with healthy consciousness at the group level. Subsequently, Alnagger et al. ^29^ extended this approach to *individual* patients using patient structural connectomes within phenomenological oscillator models to represent regional activity, thereby identifying heterogeneous responses to simulated psychedelic interventions. Although these studies provide important computational support for psychedelic therapeutics, a mechanistic bridge between the cellular pharmacology of psychedelics and clinically established measures of brain function remains missing. Here, we build upon a biophysical model of psychedelic action recently developed by our group ^30^, in which 5-HT_2*A*_ receptor activation is explicitly represented through the suppression of membrane potassium leak conductance, an electrophysiologically established mechanism of serotonergic depolarisation ^31,32^. This formulation links receptor engagement directly to neuronal excitability, rather than representing pharmacological action through phenomenological changes in macroscopic dynamics. Coupled with PET-derived receptor distributions ^33^ and empirically informed 5-HT_2*A*_ receptor occupancy ^34,35^, it enables the consequences of psychedelic action to be traced from molecular targets and cellular electrophysiology to the emergence of whole-brain dynamics.

Consequently, this study constructs biophysically-grounded digital brain twins of 179 individuals (51 UWS, 75 MCS, 18 EMCS and 35 controls), integrating; individual connectomes and conduction delays, empirically motivated cortical bistability, and graded receptor-mediated modulation. This allows us to explore the effects of psilocybin across distinct clinical and anatomical profiles. We investigate how receptor engagement and its spatial distribution interact with neuronal dynamics and structural injury to shape psilocybin responsiveness, establishing a preclinical virtual bench for neurotherapeutic interventions.

## 1. Results

### 1.1. Subject-specific whole-brain modelling and perturbational protocol

Subject-specific AAL90 brain networks were simulated at four 5-HT_2*A*_ occupancy levels (a proxy for psilocybin dose), with 100 stimulation trials per level (71,600 trials; 716 subject-by-occupancy scores). Fig. 1 summarises our multiscale modelling framework, and Fig. 2 illustrates the local response to left supplementary motor area stimulation (a), propagation relative to matched sham simulations (b,c), and representative binary activation maps across occupancy levels (d).

**Figure 1:**
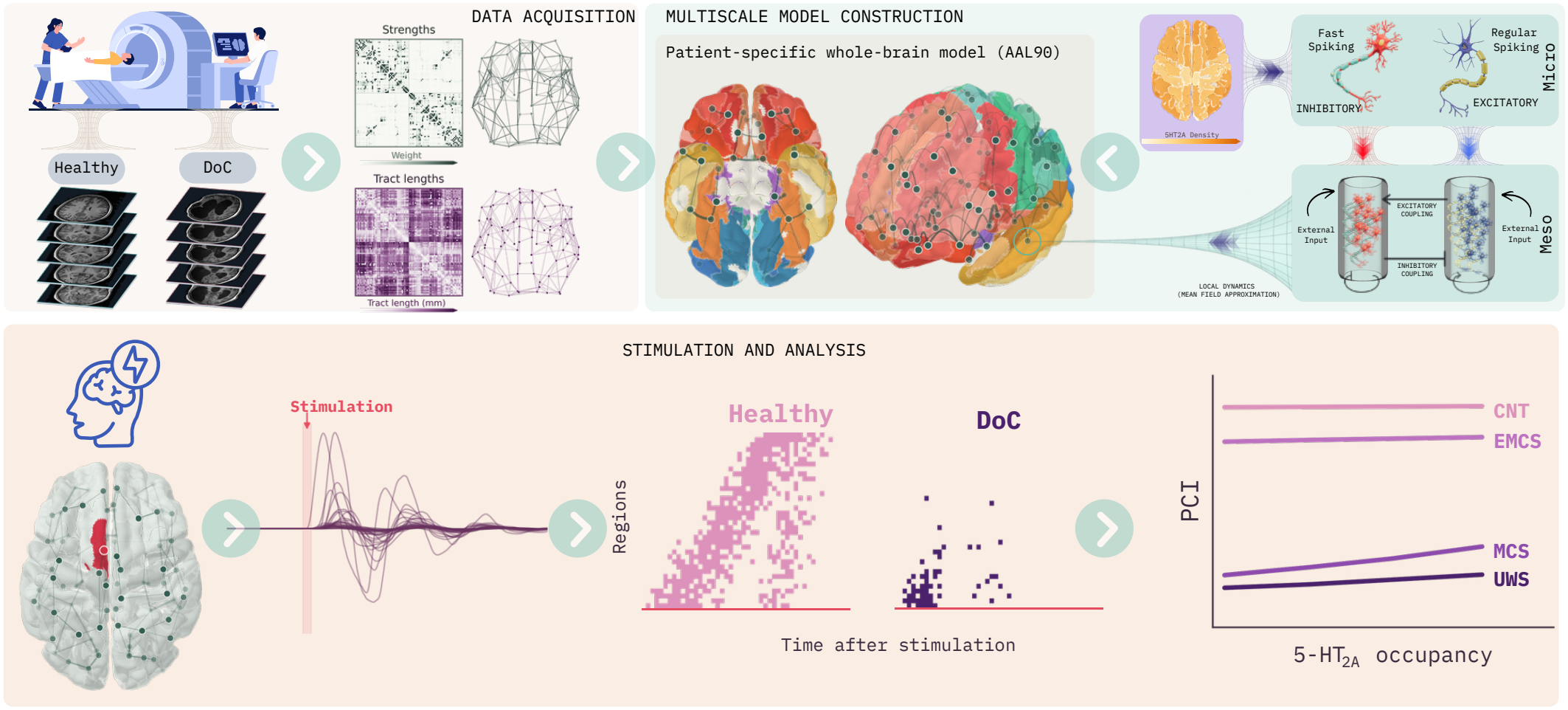
Multiscale construction, stimulation, and analysis of patient-specific whole-brain models of disorders of consciousness. Schematic overview of the computational framework, from subject-specific structural imaging and single-neuron biophysics to whole-brain simulations and perturbational complexity analysis. Data acquisition (top left): Diffusion-weighted MRI and structural imaging data from healthy controls (CNT) and patients with disorders of consciousness (DoC) are used to reconstruct individual structural connectomes, yielding weighted connectivity matrices describing interregional connection strengths and tract-length matrices determining conduction delays. Multiscale model construction (top right): Each subject’s structural connectome is parcellated according to the Automated Anatomical Labeling atlas (AAL90) and used to couple 90 regional neural population models. At the microscopic scale, adaptive exponential integrate-and-fire (AdEx) neurons represent excitatory and inhibitory cellular dynamics, including the effects of serotonergic 5-HT_2*A*_ receptor activation on membrane conductances. These dynamics are approximated at the mesoscopic scale using AdEx mean-field models, which are subsequently coupled through the subject-specific structural connectivity and conduction delays to construct a biophysically informed whole-brain model. The spatial distribution of 5-HT_2*A*_ receptors determines the regional strength of simulated psilocybin-like modulation. Stimulation and analysis (bottom): Each whole-brain model is subjected to a focal TMS-like perturbation, and the resulting spatiotemporal propagation of neural activity is quantified using the perturbational complexity index (PCI). Within this study the PCI algorithm is applied following the procedure from empirical data, however, we here apply it to a simulated TMS-like perturbation. The complexity of evoked responses is evaluated across increasing simulated 5-HT_2*A*_ receptor occupancy, revealing distinct, state-dependent responses in healthy controls, patients who have emerged from the minimally conscious state (EMCS), patients in a minimally conscious state (MCS), and patients with unresponsive wakefulness syndrome (UWS).

**Figure 2:**
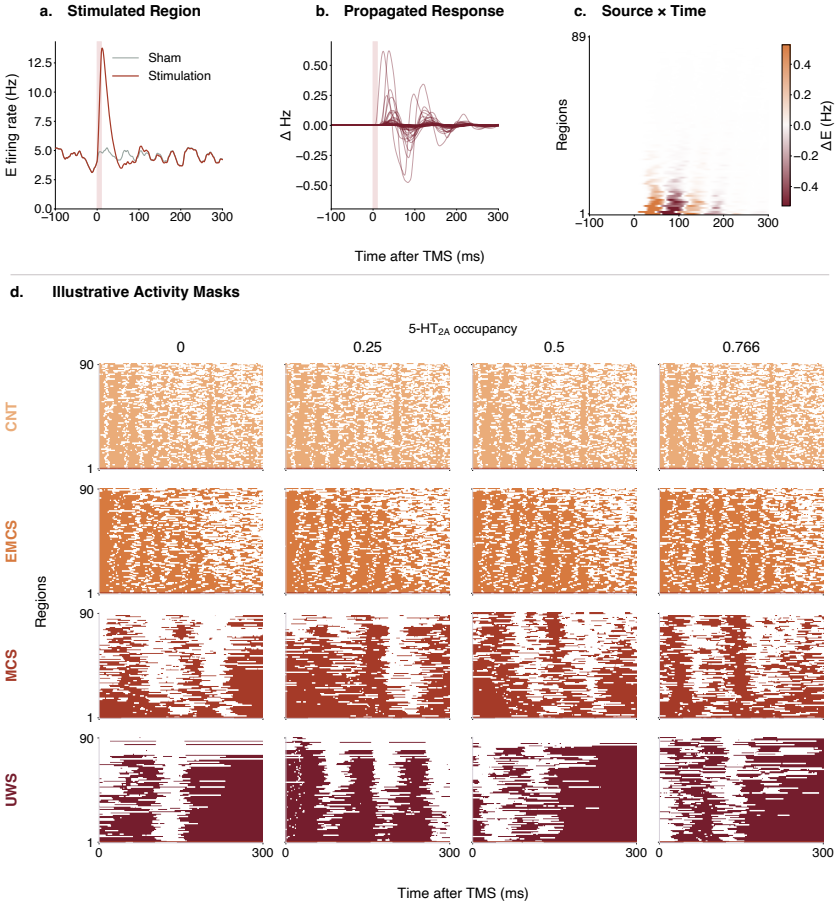
Stimulation, propagation and occupancy-dependent activation in the AdEx whole-brain model. **a**, Illustrative example of an excitatory firing rate at the stimulated region following a 10-ms pulse and in a matched sham simulation. **b**, Pulse-minus-sham responses in the other 89 regions. **c**, The corresponding regional response over time; the stimulated region is omitted so that smaller propagated responses remain visible. **d**, Representative single-trial binary activation maps show one subject per condition across four 5-HT_2*A*_ occupancy levels. Within each row, the same subject and trial are shown throughout; the stimulated region is ranked first, followed by regions in a fixed activity-based order.

### 1.2. Baseline perturbational complexity stratifies diagnostic groups

At zero simulated psilocybin dose, subject-level PCI was highest in healthy controls, followed by EMCS, MCS and UWS (Fig. 3a). The respective group means and between-patient standard deviations were 0.814 ± 0.008, 0.708 ± 0.043, 0.355 ± 0.086, and 0.261 ± 0.052. Subject-level PCI differed significantly across groups (Kruskal–Wallis *H*_3_ = 151.34, *p* = 1.35 × 10^−32^), with all six pairwise comparisons remaining significant after Holm correction (two-sided Mann–Whitney tests; adjusted *p* ≤ 3.49 × 10^−9^). Even for the two closest group means, MCS exceeded UWS by 0.0942 (95% patient-bootstrap CI 0.070–0.118; adjusted *p* = 2.22 × 10^−17^). These distributions emerge from subject-specific structural connectivity coupled with empirically informed, group-assigned neuronal adaptation, whose respective contributions to pharmacological responsiveness are examined below (Fig. 4a–d). Across all 141 patients with a CRS-R score (See Extended Data Table 4), subject-specific simulated baseline PCI was positively correlated with CRS-R total score (Spearman’s *ρ* = 0.745, *p* = 3.34 × 10^−26^: Extended Data Fig. 2).

**Figure 3:**
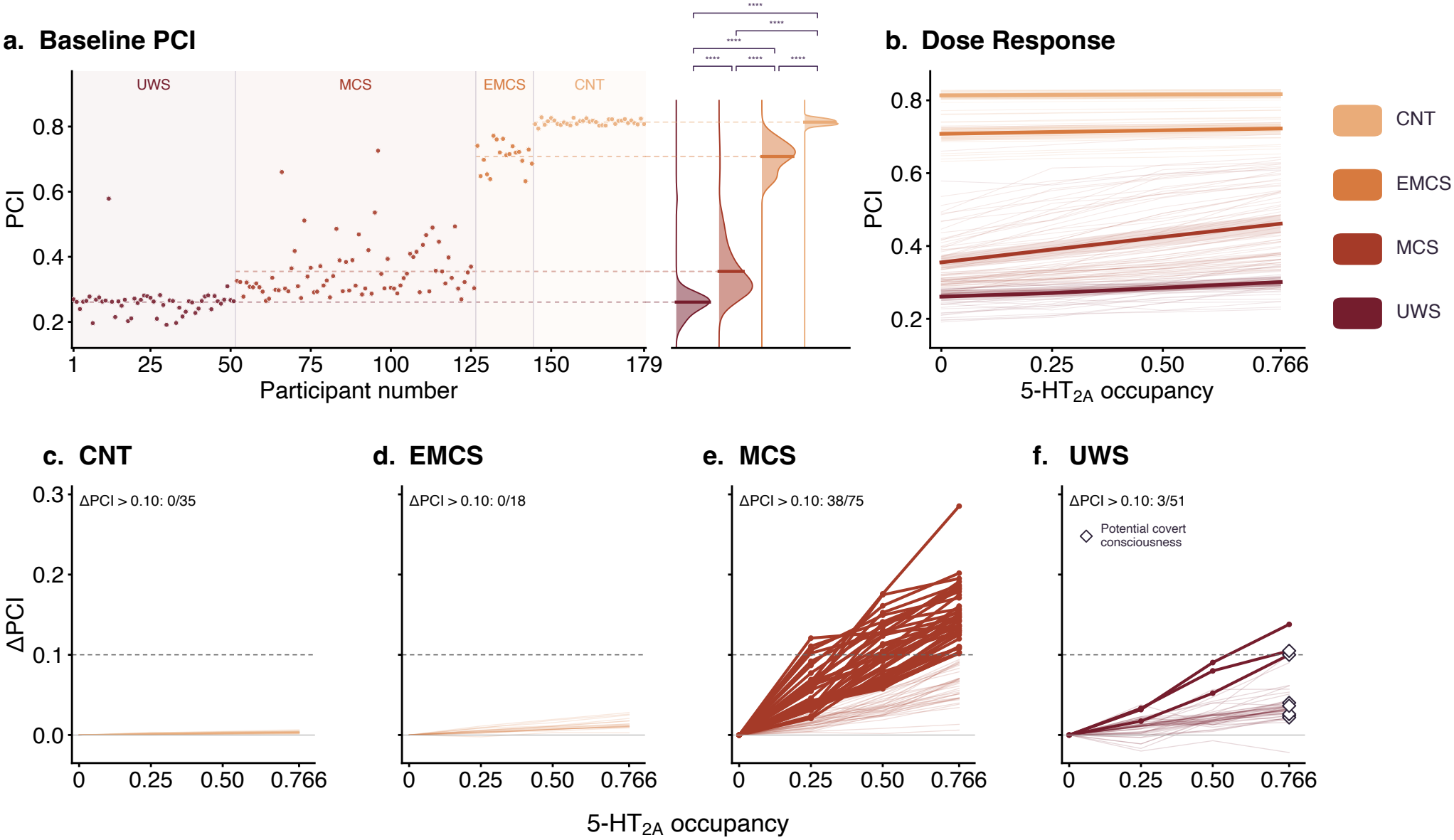
Diagnostic-group separation and simulated psilocybin response. **a**, PCI without simulated psilocybin, with subjects arranged by diagnostic condition (UWS, MCS, EMCS, CNT) and subject ID within cohort. Each point is one subject’s mean PCI. Cohort-coloured dashed lines indicate group means corresponding to the half-violin distributions; solid bars within the distributions mark the same means. Brackets denote all six two-sided pairwise Mann–Whitney comparisons, adjusted together by Holm’s method (**** *p <* 10^−4^ for each comparison). **b**, PCI across simulated 5-HT_2*A*_ occupancy (a proxy for psilocybin dose): faint lines show individual patients, thick lines show group means, and shaded bands show 95% patient-bootstrap confidence intervals. Occupancy is the simulated receptor-engagement fraction. **c,d,e,f**, Within-patient changes from zero occupancy on a common vertical scale. The dashed horizontal line marks the strong-response criterion, of patient-specific ΔPCI *>* 0.10, by occupancy 0.766. Thicker traces highlight the high responders in MCS and UWS. Open diamonds in **f**, identify seven UWS patients with reported evidence of potential covert consciousness.

**Figure 4:**
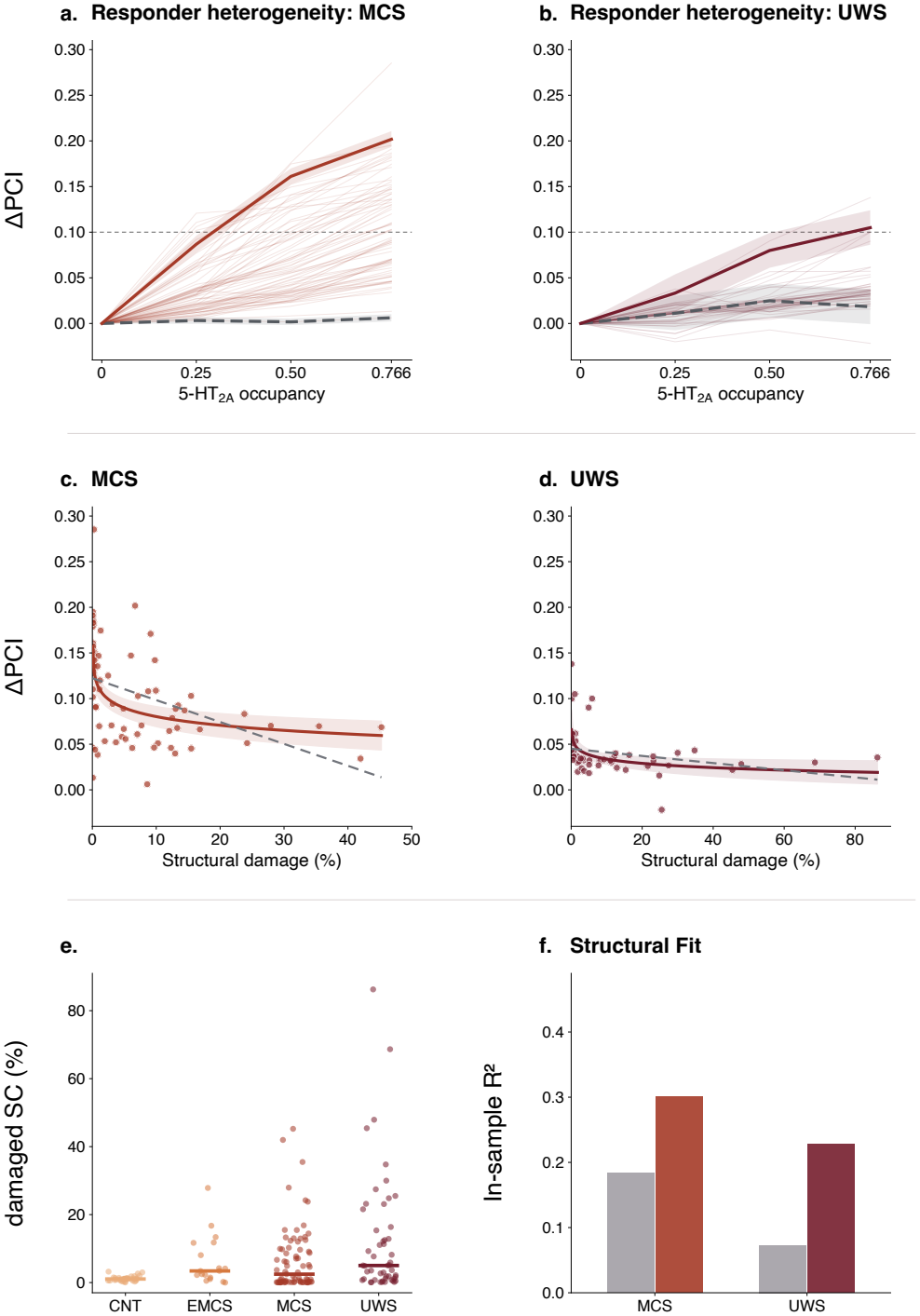
Patient-specific structural disconnection is associated with heterogeneous PCI responses at fixed cohort-assigned adaptation. **a,b**, High and low responders within MCS and UWS. Thick coloured curves show high responders and thick dashed grey curves show low responders, with 95% bootstrap bands; faint curves show the remaining patients. The horizontal dashed line marks the ΔPCI *>* 0.10 responder criterion. **c,d**, PCI change against the percentage of zero-weight structural edges in MCS and UWS. Coloured solid lines show fits using the logarithm of this percentage plus a fixed offset, with HC3 95% confidence bands; grey dashed lines show fits to the raw percentage. *e*, Patient-level distributions of zero-weight edge percentages across the four cohorts; horizontal marks indicate medians. **f**, In-sample *R*^2^ for the raw-percentage fits (grey) and log-predictor fits (coloured) in MCS and UWS. Zero-weight edges are an operational measure of structural disconnection, not individually verified lesions.

### 1.3. Psilocybin enhances perturbational complexity preferentially in MCS and UWS

Increasing the simulated psilocybin dose increased mean PCI across all four diagnostic groups, although the magnitude of change differed markedly (Fig. 3b). The largest increase from zero to maximal dose occurred in MCS (ΔPCI_*LZ*_ = 0.106, 95% CI 0.094–0.118), followed by UWS (0.040, 95% CI 0.034– 0.047), EMCS (0.0145, 95% CI 0.011–0.018), and healthy controls (0.0034, 95% CI 0.003–0.004). All four changes were significant in subject-level sign-flip tests after Holm correction across 12 condition-by-dose comparisons (each adjusted *p* = 0.00024). The increase in MCS exceeded that in UWS by 0.0660 (95% CI 0.05–0.08; adjusted *p* = 0.00006 across the three simulated MCS–UWS dose contrasts). A mixed-effects model of patient-level scores further supported a condition-by-dose interaction (likelihood-ratio 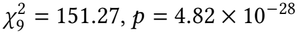). Despite being statistically detectable owing to low interindividual variability in paired changes, the increase in healthy controls was negligible in absolute magnitude. Further, there was no significant difference in PCI curves across the simulated psilocybin dose between MCS+ (*n* = 57) and MCS− (*n* = 18) in either patient-level area under the curve (*P* = 0.318), in change at maximal dose (*P* = 0.191), nor proportion exceeding a high-response threshold of ΔPCI *>* 0.10 (27/57 versus 11/18; Fisher’s exact *P* = 0.419). Among the MCS and UWS patients (*n* = 126), recorded sedation status was not associated with patient-level ΔPCI at maximal dose after adjustment for diagnosis (sedated minus non-sedated: *β* = 0.00411, 95% CI − 0.01261 to 0.02082; *P* = 0.630).

To investigate the contribution of receptor topography to pharmacological dose responsiveness, we repeated the maximal-occupancy simulations using spatially reshuffled receptor densities and a uniform mean-density map (Extended Data Fig. 3). In MCS, the empirical receptor map produced a mean ΔPCI of 0.1062, exceeding both the reshuffled map (0.0967; paired difference 0.0095, 95% patient-bootstrap CI 0.007–0.013; Holm-adjusted *p* = 4.0 × 10^−6^) and the uniform map (0.0954; paired difference 0.0108, 95% CI 0.0075–0.0145; adjusted *p* = 4.0 × 10^−6^). In UWS, neither manipulation actually changed the simulated response. Thus, disrupting the empirical spatial organisation of 5-HT_2*A*_ receptors attenuated the increase in perturbational complexity in MCS, whereas no comparable effect was established in UWS.

The digital patient responses revealed substantial within-group heterogeneity in pharmacological dose responsiveness, particularly in MCS (Fig. 3b–f). We defined a strong simulated response as a baseline-relative increase of ΔPCI_*LZ*_ *>* 0.10. This magnitude is substantial relative to the 0–1 PCI scale and approaches the 0.13-unit separation between the highest PCI observed during unconsciousness and the lowest observed during alert wakefulness reported in empirical TMS–EEG studies ^19^. Although empirical and simulated PCI are not assumed to be numerically interchangeable, these landmarks provide a reference for defining substantial individual dynamical changes. Applying this criterion at maximal psilocybin dose (PCI_0.766_ − PCI_0_ *>* 0.10), 38 of 75 MCS patients (50.7%) and 3 of 51 UWS patients (5.9%) were classified as strong model responders, whereas no CNT or EMCS participants exceeded this threshold.

The three strongest UWS responders were subjects 27 (ΔPCI = 0.138), 44 (0.105), and 30 (0.10003). Two of these three patients had independent clinical findings suggestive of residual or covert consciousness. Subject 30, a non-sedated patient with hypoxic-ischaemic injury following cardiac arrest, underwent MRI 38 days after injury and had demonstrated a positive mental-imagery response during fMRI. Subject 44, who sustained a traumatic brain injury in a road traffic accident, underwent MRI 447 days after injury and had preserved cerebral metabolism on positron emission tomography (PET) scans. Of the seven UWS patients with such clinically annotated covert consciousness, these two were above-threshold responders to serotonergic modulation (Fig. 3f). Neither these clinical annotations nor functional evidence of covert consciousness informed model construction or parameterisation. Although exploratory, this correspondence raises the possibility that susceptibility to serotonergic modulation may reveal otherwise concealed capacities for complex neural dynamics in behaviourally unresponsive patients.

### 1.4. Individual structural disconnection constrains pharmacological responsiveness

Next, strong responses were more prevalent in MCS than UWS (50.7% versus 5.9%; two-sided Fisher exact test, Holm-adjusted *p* = 5.84 × 10^−8^). Similarly, interindividual variability in PCI gains at maximal psilocybin dose was also greater in MCS (SD: 0.0536 versus 0.026; median-centred Brown–Forsythe test, Holm-adjusted *p* = 3.62 × 10^−8^), exceeding the uncertainty in individual 100-trial mean changes in both groups (0.007 in MCS and 0.009 in UWS). Since neuronal adaptation strength (*b*_*e*_) was fixed within each condition, we investigated whether this heterogeneity was associated with individual structural connectivity.

Representative patient trajectories illustrate this variability at fixed adaptation strength (Fig. 4a,b): at *b*_*e*_ = 32 pA, MCS patients 27 and 3 exhibited PCI gains of 0.202 and 0.006, respectively, whilst at *b*_*e*_ = 40 pA, UWS patients 44 and 46 exhibited gains of 0.105 and 0.018. Greater structural disconnection, quantified as the proportion of zero-weight connections, was associated with smaller PCI gains in both cohorts (MCS: Spearman *ρ* = −0.546, adjusted *p* = 1.60 × 10^−6^; UWS: *ρ* = −0.475, adjusted *p* = 0.0013; Fig. 4c,d). Multiple-comparison correction covered six tests: zero-weight edge fraction, total edge weight and stimulated-region weighted strength in both cohorts. Across the 35 healthy control connectomes, the 5th–95th percentile range of zero-weight edge fractions was 0.267–2.752%. Their proportion therefore provides an operational measure of structural disconnection and a proxy for individual lesioned connections.

Zero-weight edge percentages were strongly right-skewed, reaching 45.2% in MCS and 86.3% in UWS (Fig. 4e). To mitigate the influence of extreme connectomes, we compared linear fits to raw percentages with fits using their base-10 logarithm, adding a fixed half-edge offset to retain patients without zero-weight connections. Logarithmic fits yielded lower AIC and higher in-sample *R*^2^ in both cohorts (Fig. 4c,d,f): in MCS, AIC was −250.0 versus −238.4 and *R*^2^ was 0.301 versus 0.184; in UWS, AIC was −237.9 versus −228.6 and *R*^2^ was 0.228 versus 0.073. These fits support a nonlinear association in which responsiveness to psilocybin declines most steeply among relatively preserved connectomes, rather than being driven predominantly by the most disconnected networks. Compared with controls, log-predictor slopes differed in MCS (Holm-adjusted *p* = 6.63 × 10^−8^) and UWS (*p* = 0.0108), but not EMCS (*p* = 0.242).

To quantify the contribution of individual structural connectivity beyond conditions-assigned adaptation, we compared three regression models across all 179 individuals. A condition-only model explained 57.1% of the variance in endpoint ΔPCI. Adding a shared log-structural connectivity slope increased *R*^2^ to 0.668 (Δ*R*^2^ = 0.096), whilst condition-specific slopes increased it to 0.696 (Δ*R*^2^ = 0.125). Both improvements exceeded those obtained in all 10,000 within-condition permutations of structural measures (permutation *p* = 0.00010, the minimum attainable value). Individual structural disconnection therefore provides substantial additional in-sample explanatory information beyond condition assignment and its associated adaptation strength.

Although between-group differences cannot be completely disentangled from condition-assigned adaptation, these within-group associations demonstrate that individual structural organisation carries information about predicted therapeutic susceptibility at fixed neuronal physiology. These findings are consistent with a biophysical account in which structural disconnection and adaptation-mediated cortical bistability jointly constrain the capacity of surviving neuronal circuits to sustain complex perturbational responses.

### 1.5. Functional brain-state organisation across diagnostic groups and its relationship with simulated psilocybin responsiveness

Next, we analysed the empirical functional brain states and their occupation across subjects to compare to their corresponding digital brains. Clustering empirical fMRI phase-coherence patterns from 174 subjects yielded five functional brain states (IPVC criterion; Fig. 5a,b). Whilst, functional states were preserved across participants their coupling was calculated to the subject-specific structural connectivity (SC). Fractional occupancy differed significantly across diagnostic groups in four of the five states (Kruskal–Wallis tests, Benjamini–Hochberg *q* ≤ 1.04 × 10^−5^), but not state 2 (*q* = 0.180). In particular, the mean occupancy of state 5, which exhibited the strongest coupling to subject-specific SC, increased progressively from 29.5% in controls and 46.3% in EMCS to 49.9% in MCS, and 57.0% in UWS (Fig. 5a,c). All three patient groups differed significantly from controls (within-state corrected *q* = 0.0138, 1.27 × 10^−7^ and 1.77 × 10^−8^, respectively), although no MCS–UWS state occupancy comparison survived correction across the five states (all *q* ≥ 0.300).

**Figure 5:**
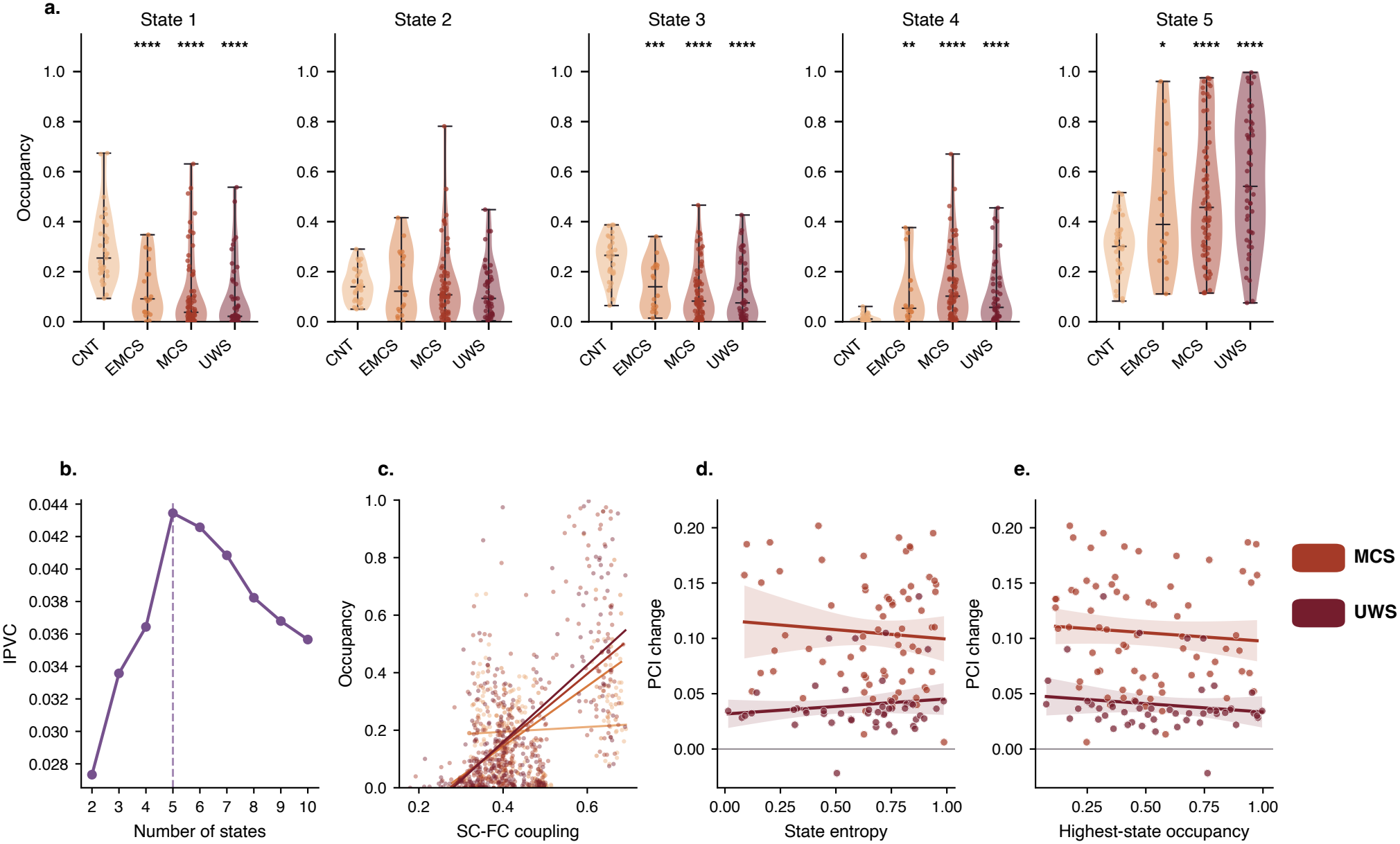
Functional brain-state organisation and simulated responsiveness to psilocybin. **a**, Fractional occupancy of five shared functional brain states estimated from concatenated AAL90 fMRI phase-coherence patterns across 174 participants. States are ordered from lowest (State 1) to highest (State 5) coupling between anatomy and function. Violin widths show occupancy distributions, dots represent individual participants, horizontal bars mark medians, and whiskers span the observed minimum and maximum. Groups comprise 35 controls (CNT), 18 participants who emerged from a minimally conscious state (EMCS), 72 in a minimally conscious state (MCS), and 49 in an unresponsive wakefulness syndrome (UWS). Stars indicate two-sided control-versus-patient Welch tests, with Benjamini–Hochberg correction across three comparisons within each state: ^∗^*q <* 0.05, ^∗∗^*q <* 0.01, ^∗∗∗^*q <* 0.001, and ^∗∗∗∗^*q <* 0.0001. **b**, Inter-pattern correlation variance (IPVC) across k-means clusters with *K* = 2–10 brain states; the maximum selected five states (dashed line). **c**, Fractional occupancy of each brain state versus subject-specific SC-FC coupling. Each subject contributes five points; coloured lines show group-wise linear fits. **d,e**, Associations between individual occupancy measures derived from functional brain states and simulated change in perturbational complexity index (ΔPCI) between zero and 76.6% 5-HT_2*A*_ receptor occupancy. Each point represents one patient (MCS, *n* = 72; UWS, *n* = 49). **d**, Normalised state occupancy entropy: the diagnosis-adjusted association was *β* = −0.00101 PCI per predictor standard deviation (95% confidence interval (CI), −0.00902 to 0.00700; two-sided *p* = 0.805, *q* = 0.805); the diagnosis interaction was *β* = 0.00755 (95% CI, −0.00679 to 0.02189; *p* = 0.302, *q* = 0.604). **e**, Occupancy of the highest SC-FC coupling state (State 5): the diagnosis-adjusted association was *β* = −0.00386 (95% CI, −0.01148 to 0.00377; *p* = 0.322, *q* = 0.643). Lines in **d** show fits from the diagnosis-interaction model; parallel lines in **e** show the common-slope model. Shading denotes 95% CIs for the fitted mean. Regression models used one observation per patient and HC3 robust standard errors. Benjamini–Hochberg correction was applied across the two displayed occupancy metrics within each regression analysis family.

We next investigated whether individual differences in functional brain-state organisation were associated with an simulated dose-induced increases in PCI in the 121 MCS and UWS digital patients with matched empirical fMRI recordings. Greater state occupancy of the highest structural-connectivity-to-functional-connectivity (SC-FC) coupling state was weakly associated with smaller simulated PCI gains (Spearman *ρ* = −0.186, *p* = 0.0407), but this association was not significant after adjusting for diagnostic condition (*β* = −0.00386 PCI per predictor standard deviation, 95% CI −0.01148 to 0.00377; *p* = 0.322, *q* = 0.643; Fig. 5e). Similarly, state-occupancy entropy (the diversity of occupation) was also not significantly associated with simulated PCI gains (*β* = −0.00101, 95% CI −0.00902 to 0.00700; *p* = 0.805, *q* = 0.805; Fig. 5d). Further adjustment for sedation status left both brain-state associations unchanged and non-significant (highest-coupling-state occupancy: *β* = −0.00368, *q* = 0.711; state-occupancy entropy: *β* = −0.00101, *q* = 0.806).

Neither the patient-specific diversity of occupied states nor the highest SC-FC coupling state occupancy was significantly associated with simulated PCI gains within conditions or after further adjustment for baseline PCI, global SC strength, and SC density. Condition-by-predictor interactions were likewise not significant. Thus, whilst functional brain-state organisation differentiated diagnostic populations, these measures did not explain individual variation in simulated psilocybin responsiveness beyond diagnostic classification.

## 2. Discussion

The emergence of psychedelics as candidate neurotherapeutics for disorders of consciousness raises a fundamental clinical question concerning whether pharmacological modulation can restore aspects of brain function despite persistent structural injury and, which patients retain the capacity to benefit? To help investigate this question, we establish a preclinical procedure leveraging biophysically grounded and multiscale digital brain twins. Our digital twins recapitulate clinically aligned perturbational dynamics, demonstrate condition-dependent susceptibility to psilocybin, and reveal how patient-specific brain networks and the spatial distribution of serotonergic targets constrain responsiveness to simulated psilocybin dose.

Here, we advocate that leveraging our digital brain twins can serve as a ‘virtual bench’ for preclinical patient screening. A central requirement of such a platform should be to capture clinically relevant indices of pathological brain function before any pharmacological intervention. Our digital twins reproduce the empirical ordering of perturbational complexity across clinical populations, with baseline PCI values in MCS (0.355) and UWS (0.261) particularly comparable to clinical observations. Casali et al. ^19^ reported 0.31 as the highest PCI observed during unconsciousness and 0.44 as the lowest during alert wakefulness, with the former subsequently validated as a diagnostic threshold^20^. Notably, without optimising against PCI, 50 of 51 UWS virtual patients exhibited baseline PCI below 0.31, whereas 45 of 75 MCS patients exceeded it. Nevertheless, empirical PCI is derived from source-reconstructed TMS–EEG recordings, whereas our estimates are computed from simulated neuronal population activity. Their numerical scales cannot therefore be assumed to be interchangeable and the number of virtual patients crossing empirically derived PCI thresholds varies substantially with the reference value considered (see Extended Data Fig. 4). Moreover, crossing a group-level empirical threshold need not indicate a substantial pharmacological response at the patient level. We therefore define strong responsiveness relative to each patient’s own baseline, selecting ΔPCI > 0.10 as an empirically motivated criterion informed by the 0.13 separation between the original empirical landmarks. We therefore do not presuppose a threshold for the recovery of consciousness, rather, our framework predicts changes in patient-specific PCI based on biophysically realistic neural population activity. And, although this is a clinically applicable index, it remains to be demonstrated whether such pharmacological compounds contain therapeutic efficacy.

Our framework suggests that the effects of simulated psilocybin dose were strongly dependent on condition, with substantial increases of PCI in MCS, smaller increases in UWS, and negligible changes in healthy controls. We note that these healthy control results of negligible change are consistent with empirical TMS–EEG observations under psilocybin ^36^. This dependence on condition provides a biophysical perspective on psychedelic therapeutics. As noted, structural brain injury can induce pathological cortical bistability in surviving neuronal circuits whereby transient OFF periods interrupt the propagation of activity and constrain complex causal interactions ^14,15,17^. The suppression of potassium leak conductance associated with serotonergic receptor activation provides a cellular mechanism through which psychedelics may counteract these constraints by enhancing neuronal excitability ^30,32^. Crucially, this mechanism does not require the restoration of lost anatomical connections, but instead alters the physiological conditions under which the remaining structural network operates. The greater susceptibility of MCS may therefore reflect an interplay between modifiable dysfunction of the underlying biophysics and sufficient preservation of the anatomical substrate necessary to sustain distributed, and complex neuronal interactions. It should be noted that our framework has implications well beyond psilocybin, and, as it currently stands, our model can be straightforwardly modified to model any other serotonergic modulator, including non-psychoactive compounds. This is an extremely promising application of our multiscale framework.

Beyond difference between conditions, substantial patient-level variability emerged in predicted psilocybin responsiveness. Despite identical local physiological parameters within conditions, 38 of 75 MCS (50.7%) and three of 51 UWS (5.9%) virtual patients surpassed our strong-response threshold. Then, greater structural disconnection was associated with smaller PCI gains, and accounting for individual structural disconnection explained an additional 12.5% of the total variance in pharmacological responsiveness beyond diagnostic classification and its associated neuronal adaptation strength. These findings provide a quantitative rationale for patient-specific digital twins in preclinical pharmacological screening, demonstrating that individual neuroanatomy carries information about therapeutic susceptibility beyond that afforded by diagnostic classification. Of particular clinical interest is that two of the three strongest UWS responders had independent neuroimaging findings suggestive of preserved brain function. Patient 44 exhibited atypically preserved cerebral metabolism in PET, while patient 30 had demonstrated covert command-following during mental-imagery fMRI, something usually seen in EMCS. Neither observation informed our multiscale models. Although exploratory, this correspondence raises the possibility that the structural and dynamical organisation supporting residual conscious processing may also confer a capacity to respond to pharmacological modulation. A related notion emerges from recent patient-specific biophysical simulations of corticothalamic plasticity, in which the capacity to recover physiological brain rhythms was associated with preserved cerebral metabolism ^37^. Although Patient 44 aligns with this, it remains to be demonstrated across a larger cohort whether preserved metabolic markers are distinctly informative of the neurotherapeutic potential of serotonergic drugs as suggested by our results.

We also saw that the spatial organisation of molecular targets further shapes pharmacological responsiveness. In MCS, modulation according to the empirical distribution of 5-HT_2*A*_ receptors produced greater increases in perturbational complexity than spatially permuted or uniform receptor distributions, whereas this advantage was not established in UWS. This raises the possibility that the ‘dynamical advantage’ evinced by the correct receptor distribution depends on the preservation of the anatomical backbone through which it acts: Substantial damage may perhaps deem the importance of the topological distribution insignificant. Being able to interrogate this, at the molecular level, demonstrates a distinct capability of our preclinical virtual bench over macroscopic implementations of the same receptor density maps.

We caution, that the distinction between spontaneous and perturbational complexity is particularly important for the clinical translation of psychedelic therapeutics. Initial clinical investigations have reported increased spontaneous electrophysiological complexity following psilocybin or ketamine administration in patients with DoC without corresponding improvements on behavioural assessments ^12,38,39^. Conventional clinical assessments use behavioural responsiveness as a proxy for consciousness, but responsiveness itself can be compromised during acute psychedelic effects, thus affecting interpretability. While psychedelics may conceivably align signal diversity with the reported richness of subjective experience in healthy individuals ^11^, whether this confers a therapeutic benefit and similar effect in patients with neurological disorders in the absence of an improved capacity to interact with the external environment remains an open question, particularly given the difficulty of establishing the valence of such experiences ^40^. Whereas spontaneous complexity may be associated with signal diversity in neural recordings ^10^, perturbational complexity probes the capacity of the brain to sustain distributed and differentiated causal interactions argued to be fundamental to consciousness ^41^. Therefore in comparison to spontaneous complexity, an increase in PCI in patients with DoC may therefore provide more convincing evidence for the restoration of a previously compromised capacity for consciousness. As prospective studies of psychedelic interventions following severe brain injury begin to emerge ^13^, our findings motivate the inclusion of perturbational complexity alongside behavioural assessments and spontaneous neurophysiological measures to provide a more comprehensive evaluation of therapeutic outcomes. If the link between pharmacologically-induced increases in PCI and increased consciousness can be experientially established in this context, it further motivates mechanistic, patient-specific digital twins as a preclinical multiscale virtual bench for investigating pharmacological action more broadly.

Our analysis of functional brain states, which revealed a progressive increase in the occupancy of functional connectivity states most closely coupled to *patient-specific* structural connectomes across diagnostic populations, extends previous similar group-level observations in humans ^42^ and macaques ^43^ to a large patient cohort. However, our results suggest that neither the patient-specific occupancy of the highest SC-FC coupling state nor state-occupancy entropy was significantly associated with simulated pharmacological responsiveness, as measured with PCI. These findings suggest that empirical fMRI signatures alone do not necessarily capture susceptibility to pharmacological intervention, motivating an explicitly mechanistic investigation of therapeutic responsiveness as done here. Digital twins are increasingly leveraged to investigate disease mechanisms and guide therapeutic discovery ^23,24^. Recently, biophysical brain twins of nearly 7,000 individuals across the ageing and dementia spectrum demonstrate this scalability ^44^, whilst personalised simulations of psychedelic modulation in Alzheimer’s disease suggest relevance beyond DoC ^45^. Our framework extends these approaches to mechanistic preclinical screening by systematically manipulating receptor occupancy, molecular target organisation, and pharmacological mechanisms across individual networks. Although we investigate psilocybin here, this framework is not restricted to psychedelic interventions. It could also accommodate non-hallucinogenic serotonergic compounds ^46,47^. Incorporating their compound-specific cellular mechanisms would enable comparative investigation of candidate therapeutics before clinical exposure.

Several limitations warrant mention here. First, our model captures a specific cellular mechanism of psilocybin action and its acute dynamical consequences, rather than its broader pharmacological or longer-term neuroplastic effects. Our model can include a wide range of receptor types and allows us to understand their heterogeneous effects. Second, surface-based modelling of TMS-induced electric fields and biophysically informed transformations of simulated neuronal activity into EEG-like signals would facilitate more direct comparisons with empirical TMS–EEG measurements ^48^. However, our framework is strengthened by enabling stimulation at sites where empirical TMS–EEG is limited by muscular artefacts and source reconstruction methods. Further, biological refinement through second-order mean-field formulations would account for population fluctuations and their feedback onto mean activity ^49–51^, while region-specific mean-field models would enable a more realistic representation of subcortical physiology, particularly thalamocortical interactions ^37,52^.

Ultimately, incorporating aetiology-specific patterns into future surface-based whole-brain models, alongside comparisons between predicted and empirically observed pharmacological responses would strengthen the preclinical utility of this multiscale framework. By bridging cellular pharmacology, individual structural brain injury, and clinically relevant indices, our virtual bench enables investigation of whether, and under what conditions, emerging neurotherapeutics may enhance consciousness-related brain function.

## 3. Methods

### 3.1. Cohort characteristics

The study was approved by the Ethics Committee of the Faculty of Medicine at the University of Liège (DoC: 2009/241). Written informed consent was obtained from healthy controls and from the legal representatives of patients with disorders of consciousness (DoC). The MRI dataset partially reuses Liège acquisitions reported previously ^29,53,54^. Of 189 original participants, 10 patients in coma were excluded, leaving 179 individuals: 144 patients and 35 healthy controls (CNT). The patients comprised 51 with unresponsive wakefulness syndrome (UWS; 17 females; age range 16–83 years; mean age ± SD, 47.8 ± 16.0 years), 75 in a minimally conscious state (MCS; 31 females; 19– 74 years; 44.1 ± 16.4 years), and 18 who had emerged from MCS (EMCS; 6 females; 17–49 years; 33.8 ± 10.5 years). Overall, 54 patients were female (37.5%) and mean patient age was 44.1 ± 16.2 years. Healthy controls included 14 females (age range 19–72 years; 40 ± 14 years). Median time from injury to MRI [interquartile range] was 2.4 [1.1–11.0] months in UWS, 10.6 [2.9–25.1] months in MCS, and 12.9 [4.7–27.4] months in EMCS (7.8 [1.5– 21.3] months overall). Traumatic brain injury, including mixed traumatic and non-traumatic injuries, was recorded in 15 UWS, 39 MCS, and 13 EMCS patients; the remaining 36, 36, and 5 patients, respectively, had non-traumatic etiologies. Sedation during MRI was recorded in 22/51 UWS, 46/75 MCS and 11/18 EMCS patients. For the patient-level functional-connectivity analyses, we repeated the MCS/UWS association models with sedation status included as a covariate.

Patients were excluded if they presented with (i) a history of significant neurological, neurosurgical or psychiatric conditions preceding the brain injury responsible for their DoC; (ii) contraindications to MRI, including implanted electronic devices or external ventricular drains; (iii) medical instability; or (iv) extensive brain damage involving more than two-thirds of a cerebral hemisphere. Behavioural assessment was performed by trained clinical staff using the Coma Recovery Scale–Revised (CRS-R). For patients in the acute phase (*<* 28 days following injury), the assessment performed on the day of MRI acquisition was retained. For patients in the prolonged phase, assessments were repeated five times over 14 days, and the assessment with the highest total CRS-R score was retained. We note that there were three patients for which the CRS-R was administered and a diagnosis was given, yet the scores were not recorded in the hospital database and were therefore unavailable. These data pertain to the de-identified patients u09, m39, and e02. All individual demographic and clinical characteristics are provided in Extended Data Table 4.

### 3.2. Neuroimaging acquisition and connectome reconstruction

#### 3.2.1. MRI acquisition

Structural, functional and diffusion-weighted MRI data were acquired using a 3T Siemens Trio scanner (Siemens, Munich, Germany). Resting-state blood oxygen level-dependent (BOLD) fMRI data were acquired using a gradient-echo echo-planar imaging (EPI) sequence comprising 300 volumes and 32 transverse slices, with a repetition time (TR) of 2,000 ms, echo time (TE) of 30 ms, flip angle of 78°, isotropic voxel resolution of 3 mm and field of view (FOV) of 192 × 192 mm^2^. High-resolution anatomical images were acquired using a three-dimensional T1-weighted magnetisation-prepared rapid gradient-echo (MP-RAGE) sequence comprising 120 transverse slices, with TR = 2,300 ms, flip angle = 9°, voxel resolution of 1.0 × 1.0 × 1.2 mm^3^ and FOV of 256 × 256 mm^2^. Diffusion-weighted MRI (dMRI) data were acquired using an EPI sequence with 64 noncollinear diffusion-encoding gradient directions, a *b*-value of 1,000 s/mm^2^, TR = 9,700 ms, TE = 92 ms, isotropic voxel resolution of 2 mm and a reported FOV of 256 mm^2^. Total dMRI acquisition time was 14 min 47 s.

#### 3.2.2. Functional and anatomical image preprocessing

Functional and anatomical images were preprocessed using the FMRIB Software Library (FSL, version 6.0; FMRIB Analysis Group, Oxford, UK) ^55^. T1-weighted anatomical images were processed using `fsl_anat`, including brain extraction, correction of intensity inhomogeneities and spatial normalisation. Resting-state fMRI preprocessing was performed using FSL’s Multivariate Exploratory Linear Optimised Decomposition into Independent Components (MELODIC). The first five volumes of each acquisition were discarded. Subsequent preprocessing included head-motion correction (MCFLIRT), brain extraction (BET), spatial smoothing with a Gaussian kernel of 5 mm full width at half maximum (FWHM), rigid-body registration and temporal high-pass filtering with a cut-off period of 100 s.

To remove physiological and non-neuronal sources of signal variance, single-session independent component analysis (ICA) was performed separately for each functional acquisition. Components were manually inspected in the MELODIC viewing mode of FSLeyes and classified according to their spatial distributions, temporal profiles and frequency spectra to identify noise and lesion-related artefacts. Noise components were removed by regression using `fsl_regfilt`; residual variance associated with the six estimated head-motion parameters was subsequently removed using `fsl_glm`.

Regional BOLD time series were extracted using the Automated Anatomical Labelling atlas, comprising 90 cortical and subcortical regions, excluding the cerebellum (AAL90). Denoised functional images were registered to the corresponding T1-weighted anatomical image using FLIRT. Anatomical images were registered to standard MNI space using 12-degree-of-freedom affine registration (FLIRT), followed by non-linear registration (FNIRT). The transformations were concatenated and inverted to map the AAL90 parcellation from MNI space into each participant’s native functional space. Nearest-neighbour interpolation preserved discrete anatomical labels. Regional binary masks were generated using `fslmaths`, and representative BOLD time series were obtained by averaging the signal across voxels within each mask using `fslmeants`.

#### 3.2.3. Structural connectivity and conduction delays

Subject-specific structural connectomes were reconstructed from dMRI following the previously described pipeline ^29^. Preprocessing in MRtrix3 included image denoising, removal of Gibbs ringing artefacts, and correction for head motion, eddy-current distortions and susceptibility-induced geometric distortions. A subset of acquisitions exhibited scanner-table vibration artefacts previously documented for this scanner model ^56,57^. These artefacts appeared as abnormally elevated left–right diffusion on directionally encoded colour fractional anisotropy (RGB-FA) maps. To mitigate their influence, diffusion-weighted volumes for which the absolute magnitude of the *x*-component of the diffusion-encoding gradient exceeded a participant-specific threshold were excluded ^57^. Two assessors determined these thresholds through iterative visual inspection of RGB-FA maps generated using different thresholds.

Fibre orientation distributions (FODs) were estimated using constrained spherical deconvolution (CSD), accounting for white matter, grey matter and cerebrospinal fluid. For the primary cohort, comprising single-shell diffusion acquisitions with additional non-diffusion-weighted (*b* = 0) images, three-tissue CSD was performed using MRtrix3Tissue (version 5.2.8; https://3tissue.github.io). Whole-brain probabilistic tractography was performed using second-order integration over fibre orientation distributions (iFOD2) with dynamic seeding. For each participant, 20 million streamlines were generated using a step size of 0.8 mm, maximum angular deviation of 45° between successive steps, minimum and maximum streamline lengths of 5 and 250 mm, respectively, and tracking cut-off of 0.08. Individual streamline weights were estimated using spherical-deconvolution informed filtering of tractograms 2 (SIFT2) to improve quantitative correspondence between tractography-derived connectivity and the diffusion signal.

The AAL90 atlas was transformed into each participant’s native diffusion space using FLIRT and FNIRT. Structural connectivity matrices were constructed using MRtrix3’s `tck2connectome` command, summing SIFT2-derived streamline weights between pairs of regions. The `-scale_invnodevol` option accounted for differences in regional volume and reduced bias towards larger regions.

To preserve interindividual variation in connection strength, all structural connectivity matrices were divided by the same scalar:

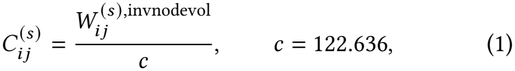

where *s* indexes participants, 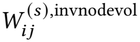 is the volume-scaled SIFT2 weight between regions *i* and *j*, and *c* is the largest non-zero off-diagonal weight across the 35 healthy control connectomes (full precision in Extended Data Table 2). Matrices were not normalised by row or column or rescaled separately for each participant. Zero-weight connections were retained. Their proportion was used as an operational measure of structural disconnection, without assuming that each zero-weight connection was an individually verified lesion. Individual tract lengths were retained and used to determine conduction delays at a common conduction velocity of 4 m/s.

### 3.3. Construction of the AdEx whole-brain model

Each AAL90 region was represented by a stochastic first-order adaptive exponential integrate-and-fire (AdEx) mean-field model, constructed from the dynamics of excitatory and inhibitory spiking neurons. Rather than explicitly simulating thousands of individual neurons in each region, this formulation describes collective activity through biophysically informed neuronal input–output relationships ^49,50,58,59^. We first describe the underlying single-neuron and synaptic mechanisms, followed by their reduction to the regional mean-field equations.

#### 3.3.1. Single-neuron and synaptic dynamics

At the single-neuron level, the AdEx model describes the membrane potential *v*_*k*_ and adaptation current *w*_*k*_ of neuron *k*. We employ a split-leak formulation in which potassium and sodium leak conductances are represented separately, allowing serotonergic modulation to act upon the underlying membrane conductances, particularly of the potassium channel. This formulation is motivated by established neuromodulatory effects of psilocybin on neuronal membrane and potassium conductance ^31^ properties and follows recent AdEx-based implementations of serotonergic receptor activation ^30^. The dynamics are given by

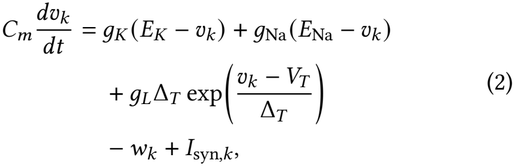

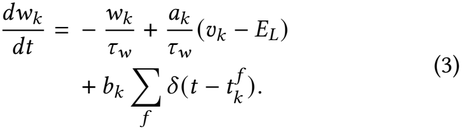

Here *C*_*m*_ denotes membrane capacitance; *g*_*K*_ and *g*_Na_ are potassium and sodium leak conductances, with reversal potentials *E*_*K*_ and *E*_Na_, respectively. Their sum defines the total leak conductance, *g*_*L*_ = *g*_*K*_ + *g*_Na_, and the effective leak reversal potential is

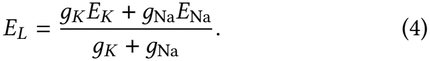

The exponential term describes rapid action-potential initiation, with *V*_*T*_ denoting its effective voltage threshold and Δ_*T*_ the sharpness of spike initiation. When the membrane potential reaches the spike-detection threshold, a spike is registered and the membrane potential is reset to *V*_reset_:

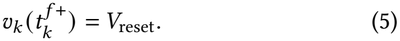

In the microscopic regular-spiking excitatory and fast-spiking inhibitory cells used for transfer-function fitting, *V*_*T*_ = −50 mV for both populations, whereas Δ_*T*_ = 2 mV for excitatory cells and 0.5 mV for inhibitory cells. These exponential-onset parameters are distinct from the spike-detection threshold: a spike was registered when *v*_*k*_ *> V*_cut_ = 30 mV.

In Eq. 3, *τ*_*w*_ determines the timescale of adaptation decay, *a*_*k*_ controls subthreshold adaptation, and *b*_*k*_ determines spike-triggered adaptation. Each spike at time 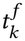 produces an instantaneous increment 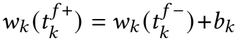, already represented by the impulse term, thereby providing activity-dependent negative feedback on neuronal excitability. Subthreshold adaptation was disabled for both populations (*a*_*e*_ = *a*_*i*_ = 0), as was inhibitory spike-triggered adaptation (*b*_*i*_ = 0). Thus, only excitatory neurons retained spike-triggered adaptation.

In our model, neurons interact through conductance-based synaptic currents,

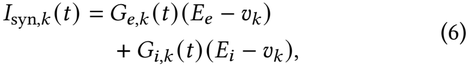

where *G*_*e,k*_ and *G*_*i,k*_ denote summed excitatory and inhibitory synaptic conductances, and *E*_*e*_ and *E*_*i*_ their respective reversal potentials. Each presynaptic spike increases the corresponding conductance by a quantal amplitude *Q*_*e*_ or *Q*_*i*_, followed by exponential decay with time constants *τ*_*e*_ and *τ*_*i*_, respectively. Each regional population model was based on a reference network of 10,000 neurons (80% excitatory and 20% inhibitory), with recurrent connection probability 0.05, corresponding to mean recurrent convergences of 400 excitatory and 100 inhibitory contacts per neuron. The model additionally included 400 external excitatory contacts. Local parameters were *C*_*m*_ = 200 pF, *Q*_*e*_ = 1.5 nS, *Q*_*i*_ = *Q*_*i*→ *e*_ = 5 nS, *τ*_*e*_ = *τ*_*i*_ = 5 ms, *E*_*e*_ = 0 mV and *E*_*i*_ = −80 mV. At zero 5-HT_2*A*_ receptor occupancy, *E*_*K*_ = −90 mV, *E*_Na_ = 50 mV and *g*_*L*_ = 10 nS, yielding baseline effective leak reversal potentials of −62 mV for excitatory and −65 mV for inhibitory neurons (Extended Data Table 2).

#### 3.3.2. Mean-field reduction and transfer functions

Next, the single-neuron dynamics were reduced to population dynamics using the conductance-based mean-field formalism derived from the master-equation approach ^49,50,59^. Under the asynchronous-input approximation, presynaptic firing rates and synaptic parameters determine the mean and fluctuations of the conductances received by a representative neuron. For a presynaptic population *β* ∈ {*e, i*}, the approximate recurrent mean conductance is *G*_*β*_ ≃ *K*_*β*_*Q*_*β*_*τ*_*β*_*r*_*β*_, where *K*_*β*_ is the mean number of presynaptic contacts and *r*_*β*_ is their firing rate. Together with the leak and adaptation currents, these conductance statistics determine the mean membrane potential *µ*_*V*_, its standard deviation *σ*_*V*_, and the voltage-fluctuation correlation time *T*_*V*_. In the subthreshold conductance approximation,

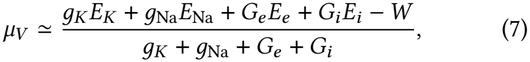

where *W* is the population-averaged adaptation current and external inputs are included in the corresponding synaptic conductance statistics. The voltage fluctuations and their correlation time are computed using the conductance-based mean-field formulation.

For postsynaptic population *α* ∈ {*e, i*}, the split-leak transfer function first calculates the effective afferent rates

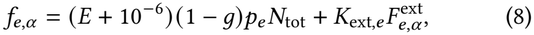

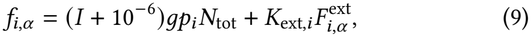

where *g* is the inhibitory-cell fraction and *p*_*e*_, *p*_*i*_ are recurrent connection probabilities. The external-rate terms include the inputs passed to the corresponding population transfer function. The 10^−6^ offset is in the model’s internal kHz rate units. The mean synaptic and total conductances and effective membrane time constant are

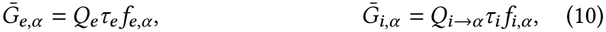

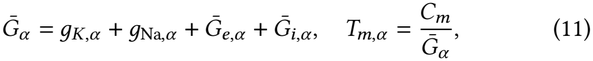

with *Q*_*i*→ *e*_ = *Q*_*i,e*_ and *Q*_*i*→ *i*_ = *Q*_*i*_.

Defining the effective postsynaptic voltage jumps

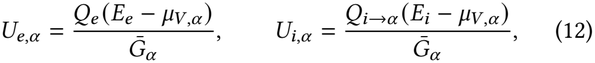

the implemented voltage-fluctuation standard deviation and correlation time are

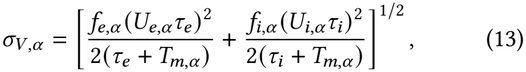

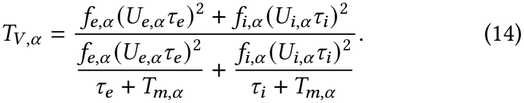

The neuronal input–output relationship is represented by a cell-type-specific transfer function *F*_*α*_ (*α* ∈ {*E, I*}), which estimates the expected firing rate of a representative AdEx neuron given its excitatory and inhibitory inputs and adaptation. In the semi-analytical approach,

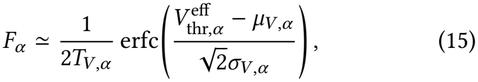

where erfc is the complementary error function and 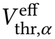 is an effective spike threshold fitted to the firing responses of the microscopic model. This approach preserves the dependence of population responsiveness on single-neuron and synaptic parameters without explicitly simulating microscopic spike trains. It also permits transfer functions to be fitted to empirical neuronal responses, where appropriate recordings are available. The transfer functions were evaluated using the split-leak formulation and fixed, newly fitted excitatory and inhibitory coefficient vectors (Extended Data Table 1). The effective threshold was represented by a second-order polynomial,

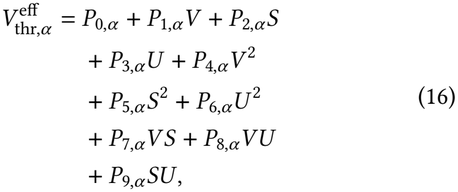

with dimensionless features

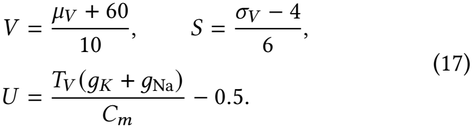

Here *µ*_*V*_ and *σ*_*V*_ are expressed in millivolts and *T*_*V*_ in milliseconds when constructing the features. Consistent voltage units were used when evaluating Eq. 15. The coefficient order is [1, *V, S, U, V* ^2^, *S*^2^, *U* ^2^, *V S, VU, SU*].

#### 3.3.3. Regional population dynamics and whole-brain coupling

A first-order closure of statistical moments of the population master equation gives the evolution of excitatory and inhibitory population firing rates in region *i*:

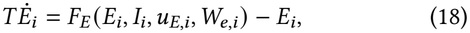

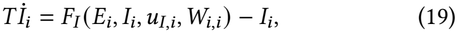

where *T* = 20 ms (note, this is a different parameter than *T*_*V*_) is the population-rate relaxation timescale, *E*_*i*_ and *I*_*i*_ are the mean firing rates, *u*_*E,i*_ and *u*_*I,i*_ denote external and long-range inputs as applicable, and *W*_*e,i*_ and *W*_*i,i*_ are population-averaged adaptation currents. This first-order approximation evolves mean firing rates and adaptation but does not include the population-rate covariance variables of a second-order formulation ^59^. Rates and transfer-function outputs were represented internally in kHz (spikes per millisecond) and converted to Hz for reporting and analysis.

At the population level, discrete spike-triggered adaptation increments become a continuous contribution proportional to the mean excitatory firing rate:

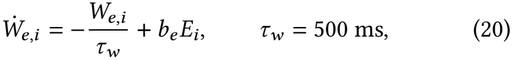

with *b*_*e*_ = 5, 15, 32 and 40 pA for CNT, EMCS, MCS and UWS, respectively. Inhibitory adaptation was again disabled on the mean field scale (*a*_*i*_ = *b*_*i*_ = 0, with *W*_*i,i*_(0) = 0), so *W*_*i,i*_ remained zero. These diagnostic-group values were chosen as biologically plausible effective adaptation strengths, representing a greater propensity for adaptation-mediated post-activation suppression in more severely impaired groups. The choice is motivated by TMS–EEG evidence of cortical OFF periods after severe brain injury and stroke ^14–16^, and neural population models in which adaptation and recurrent excitation govern sleep-like UP–DOWN activity and evoked OFF periods ^25,60^. Post-lesional bistability can also arise through disfacilitation or reduced excitatory drive, without a primary increase in adaptation ^27,61^. Within each subject, the same *b*_*e*_ was applied across AAL90 regions; where the structural connectivity provides spatial variation in long-range input. Extended Data Fig. 1 illustrates spontaneous firing-rate dynamics across the four cohorts at zero occupancy. Importantly, the model was not fitted to PCI. Further, long-range excitatory input was supplied through The Virtual Brain’s (TVB) linear coupling operator using each participant’s scaled connectome and tract lengths. Schematically,

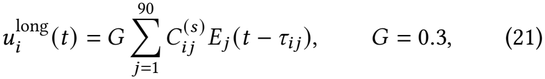

where 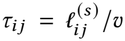 is calculated from the participant’s tract length and the common conduction velocity. The nominal background afferent excitatory rate was 0.315 Hz. A temporally correlated afferent fluctuation with a 5-ms time constant was shared across regions. The Ornstein–Uhlenbeck (OU) noise parameter of 3.5 Hz was converted to its discrete 0.1-ms update before addition to the nominal drive, and the resulting afferent rate was floored at zero. In addition, regional OU noise remained independent across regions, no spatial correlation was derived. A separate regional OU state (2-ms time constant; rate-input weight 0.0002 in model units) provided local variability. Simulations were integrated using the stochastic Heun method with a 0.1-ms step. Stochastic seeds were independent across trials and paired across occupancy conditions for each participant. The complete structural, neuronal and numerical parameter sets are given in Extended Data Table 2 and Extended Data Table 3.

### 3.4. In silico 5-HT_2A_ receptor occupancy

The normative AAL90 5-HT_2*A*_ receptor-density map was matched to the structural atlas by region label and min–max normalised across 90 regions to obtain relative regional receptor weights *ρ*_*i*_ ∈ [0, 1]. This spatial weighting is derived from PET atlases demonstrating regional heterogeneity in neurotransmitter receptor distributions ^33^. We simulated nominal receptor occupancy fractions *o* ∈ {0, 0.25, 0.50, 0.766}. The upper value was informed by the fitted maximum neocortical 5-HT_2*A*_ occupancy of 76.6% (95% CI 67.3–88.0%) reported by Madsen et al. ^34^ in eight healthy volunteers administered psilocybin, with observed post-dose occupancies reaching approximately 76%. The remaining non-zero values represent intermediate model conditions.

Receptor engagement reduced the potassium leak conductance of population *α* ∈ {*e, i*} in region *i* according to

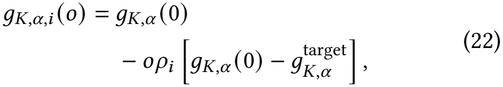

while the sodium leak conductance remained fixed. The target potassium conductances corresponded to effective leak potentials of −60.2 mV in excitatory neurons (1.8 mV above baseline) and −64.4 mV in inhibitory neurons (0.6 mV above baseline) at maximal local modulation (*oρ*_*i*_ = 1). The global occupancy parameter *o* represents nominal receptor engagement, and its product with *ρ*_*i*_ determines the magnitude of the local conductance change. In the absence of subject-specific drug-dose or plasma concentration measurements, occupancy provides a controlled and biophysically motivated model intervention. This formulation implements an electrophysiologically motivated mechanism of serotonergic modulation ^30,31^, with receptor occupancy mapped to potassium leak conductance through a linear interpolation and experimentally informed in vivo occupancy–conductance relationship. Other receptor subtypes, patient-specific variation in receptor availability, and pharmacokinetic variability were not represented in this study. All other model and stimulation parameters remained fixed across occupancy conditions.

To assess the contribution of receptor topography independently of its regional mean, we repeated the maximal-occupancy simulations in MCS and UWS using two control maps: a fixed spatial reshuffling of the 90 regional receptor weights and a spatially uniform map set to their mean (Extended Data Fig. 3). Patient-level PCI changes from zero occupancy were compared with those obtained under the empirical receptor map using the paired statistical procedure described below.

### 3.5. Perturbation and trial recordings

For each participant and occupancy, we performed 100 independent 8-s stochastic simulations, yielding 71,600 trials and 716 participant-by-occupancy scores. The first 2 s were excluded to allow the model to equilibrate. A single square pulse was delivered at a seed-determined onset selected between 2.5 and 7.5 s, with stochastic seeds and stimulation onsets paired across occupancy conditions. The stimulated region was the left supplementary motor area (index 9 in the model’s AAL90 ordering), selected as an atlas-defined medial frontal target approximating frontal sites used in empirical TMS–EEG studies of disorders of consciousness ^19,20,62^. The left SMA has also been directly targeted in navigated TMS–EEG protocols ^63^. For 10 ms, the pulse added 0.55 Hz/ms to the excitatory-rate derivative of this region without directly altering the inhibitory rate, membrane conductance, or structural connectome. This constitutes an effective population-rate perturbation designed to probe TMS-like propagation.

TVB’s temporal-average monitor recorded one sample per millisecond. Regional excitatory firing rates were retained over [−500, 500) ms relative to pulse onset, together with full-run rate-quality diagnostics. For PCI calculation, the baseline and response windows were [−300, 0) and [0, 300) ms, respectively, each comprising 300 samples consistent with previous work on TMS in silico ^20^ and in vivo ^64^. Extended Data Table 3 summarises the external drive, modulation, perturbation and recording parameters.

### 3.6. Perturbational complexity index (PCI)

Perturbational complexity was quantified from a binary region-by-time activation matrix using baseline-bootstrap thresholding and post-stimulus Lempel–Ziv complexity, following previous computational implementations of PCI in AdEx whole-brain models ^30,60^, and adapted and extended to fit more precisely with the original empirical formulation ^19,20^.

For each participant and occupancy condition, the mean *µ*_*i*_ and sample standard deviation *s*_*i*_ of the excitatory firing rate in region *i* were calculated across 100 trials and 300 pre-stimulus samples. In each of 500 baseline-bootstrap draws, 100 trial identities were sampled with replacement. For each sampled trial, 300 baseline time points were sampled with replacement, using a common time index across regions to preserve their instantaneous spatial relationships. The surrogate trial-mean response was centred by *µ*_*i*_ and divided by *s*_*i*_, and its largest absolute standardised deviation across the 90 regions was recorded at each surrogate time point. The 99th percentile of the resulting 500 × 300 spatial maxima defined the baseline-informed binarisation threshold *z*_0.99_.

Following previous computational implementations ^27,60,65,66^, this threshold was applied separately to each post-stimulus trial *q*, with positive firing-rate deviations exceeding the threshold classified as neuronal activations:

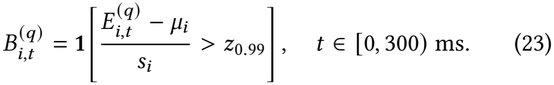

Each trial thus yielded a 90 × 300 binary activation matrix *B*, representing the spatiotemporal organisation of neuronal activations following perturbation. Before compression, regions were sorted in descending order of the number of active bins. We computed the two-dimensional Lempel–Ziv complexity count *c*_*LZ*_ (*B*) and normalised it with respect to the entropy and length of the binary matrix:

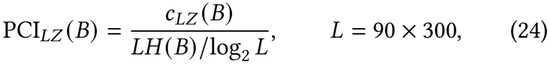

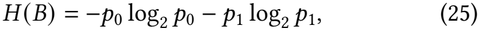

where *p*_0_ and *p*_1_ denote the fractions of inactive and active bins, respectively, with 0 log_2_ 0 = 0. PCI was set to zero when its normalisation factor was zero. Participant-level PCI was obtained by averaging the valid trial scores within each occupancy condition. Computing complexity separately for each trial, rather than from the trial-averaged response, preserves the contribution of individual stochastic realisations to the estimated perturbational complexity.

The reported PCI values are computed directly from simulated regional neuronal population activity rather than source-reconstructed TMS–EEG recordings. The model does not explicitly generate an electromagnetic field, EEG lead field, or source-reconstruction pipeline.

### 3.7. Quality control and statistical analysis

#### 3.7.1. Simulation quality control

Trials were flagged if any regional excitatory or inhibitory firing rate exceeded 150 Hz after the 2-s equilibration period.

Finite flagged trials were retained in the primary analysis. To assess the robustness of perturbational complexity to high-rate attractor states, PCI was recomputed after excluding flagged trials and evaluated using identical sets of patients across occupancy conditions. In a separate analysis of saved regional recordings, sustained high-rate episodes were defined as at least 150 ms continuously above 150 Hz within the first 300 ms following stimulation. The prevalence of high-rate episodes and the robustness of PCI to trial exclusion are summarised in Extended Data Fig. 5.

#### 3.7.2. Diagnostic-group and pharmacological comparisons

The participant, rather than the stochastic trial, was the biological unit of inference. Group summaries were based on participant-level means of valid PCI scores from up to 100 trials per occupancy. Baseline PCI was compared across the four diagnostic groups using a Kruskal–Wallis test, followed by all six two-sided pairwise Mann–Whitney tests with Holm correction. Group mean differences and uncertainty were summarised using patient-bootstrap confidence intervals. Within each group, PCI changes relative to zero occupancy were assessed using two-sided sign-flip permutation tests of paired participant-level differences (50,000 permutations), with Holm correction across the 12 group-by-occupancy comparisons (three non-zero occupancies in four groups). Group mean changes and 95% percentile confidence intervals were estimated by resampling participants 10,000 times. Differences between MCS and UWS occupancy effects were assessed using two-sided patient-label permutation tests, with Holm correction across the three non-zero occupancies.

A Gaussian linear mixed-effects model of participant-mean PCI included categorical diagnostic group, categorical occupancy and their interaction as fixed effects, and participant-specific random intercepts and linear occupancy slopes. The interaction was evaluated using a likelihood-ratio test comparing models with and without the fixed group-by-occupancy interaction.

For receptor-topography experiments, paired differences in endpoint PCI change between the empirical map and each control map were assessed using two-sided patient-paired sign-flip tests, Holm-adjusted across four comparisons (two maps in each of MCS and UWS). Mean differences were accompanied by 95% participant-bootstrap confidence intervals (Extended Data Fig. 3).

Strong model responses were defined as an absolute within-participant increase ΔPCI = PCI (0.766) − PCI (0) *>* 0.10, rather than the attainment of an absolute PCI value. The magnitude was informed by the 0.13-unit separation between the highest PCI reported during unconsciousness (0.31) and the lowest during alert wakefulness (0.44) ^19^, without treating these empirical references as validated thresholds for simulated PCI. Sensitivity to alternative absolute PCI reference values and the baseline MCS–UWS separation was evaluated in Extended Data Fig. 4. Strong-response proportions in MCS and UWS were compared using a two-sided Fisher exact test. Between-participant variability in endpoint changes was compared using a median-centred Brown–Forsythe test. Both tests are reported with Holm-adjusted *p* values in the Results.

The Fisher exact and median-centred Brown–Forsythe comparisons formed one Holm correction family of two tests. Their unadjusted *p* values were 5.84 × 10^−8^ and 1.81 × 10^−8^, respectively; the Holm-adjusted values were 5.84 × 10^−8^ and 3.62 × 10^−8^.

To quantify trial-level uncertainty, we paired the 100 trial seeds across zero and maximal receptor occupancy for each participant and calculated *d*_*is*_ = PCI_*is*_ (0.766) − PCI_*is*_ (0). The standard error of participant *i*’s mean change was 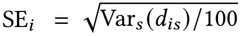, using the sample variance across seeds. The reported values summarise these patient-level standard errors as 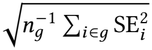 within each group: 0.00664 for MCS and 0.00872 for UWS (rounded to 0.007 and 0.009).

The exploratory model-specific PCI reference of 0.2844 was selected using only the zero-occupancy subject-mean PCI scores of 75 MCS and 51 UWS patients. At each candidate cutoff, scores at or above the cutoff were classified as MCS-like; the selected cutoff maximised Youden’s *J* = sensitivity + specificity −1. Ties were resolved by higher UWS specificity and then by the lower cutoff.

Further, to assess whether sedation status was associated with simulated responsiveness, we fitted a two-sided linear model of patient-level ΔPCI at 0.766 receptor occupancy in MCS and UWS patients (*n* = 126), with recorded sedation status and diagnosis as predictors; confidence intervals and *P* values used HC3 robust standard errors.

#### 3.7.3. Structural disconnection and pharmacological responsiveness

Within MCS and UWS, we examined associations between endpoint ΔPCI and three structural measures: the fraction of zero-weight connections, total structural edge weight and weighted strength of the stimulated region. Spearman rank correlations were evaluated within each group, with multiple-comparison correction across the six tests. Zero-weight edges were quantified as a proportion of the eligible structural connections.

Because zero-weight edge percentages were strongly right-skewed, we compared linear regressions using the raw percentages with regressions using their base-10 logarithm after adding a fixed half-edge offset to retain participants without zero-weight connections. Denoting the percentage of zero-weight edges by *d*_*s*_ and the offset by *δ*, the transformed predictor is

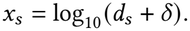

Model fits were compared using the Akaike information criterion (AIC) and in-sample *R*^2^. Log-predictor regression lines and HC3 heteroscedasticity-robust 95% confidence bands were used to visualise the structural associations. Diagnostic-group differences in log-predictor slopes were assessed relative to healthy controls, with Holm correction across the reported group contrasts.

To quantify the contribution of individual structural disconnection beyond diagnostic group and its associated adaptation strength, we compared three nested regression models across all 179 participants. Let *y*_*s*_ = ΔPCI_*s*_ and *g*_*s*_ denote the diagnostic group of participant *s*. The models were

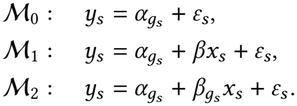

Here ℳ_0_ assigns a separate intercept to each diagnostic group, ℳ_1_ adds a shared structural slope, and ℳ_2_ permits group-specific structural slopes. The additional explanatory contribution of structural disconnection was quantified as the increase in in-sample *R*^2^ relative to ℳ_0_. Significance was assessed using 10,000 permutations in which structural predictors were shuffled within diagnostic groups, preserving the cohort-level adaptation assignments. The resulting improvements in *R*^2^ were compared with the observed improvements.

Since the prespecified adaptation parameter differed by diagnostic group, between-group comparisons reflect the combination of individual structural connectivity and assigned local adaptation. The fixed adaptation strengths within each diagnostic group allow associations with individual structural organisation to be examined independently of variation in assigned adaptation within that group.

### 3.8. Clinical CRS-R scores and PCI change, and MCS subtype analyses

CRS-R total scores were matched to baseline (zero-occupancy) simulated PCI by verified patient identifier. Their association was assessed across all patients with both measures using a two-sided Spearman rank correlation (*n* = 141), with one observation per patient.

MCS+ (*n* = 57) and MCS− (*n* = 18) were compared using two-sided Mann–Whitney *U* tests for ΔPCI at 0.766 occupancy and the area under each patient’s ΔPCI–occupancy curve, calculated by trapezoidal integration and divided by 0.766. The proportions exceeding ΔPCI *>* 0.10 were compared using a two-sided Fisher’s exact test. These MCS subtype comparisons were exploratory and their *P* values were unadjusted.

### 3.9. Functional brain states and simulated psilocybin responsiveness

Functional brain-state analyses included 174 participants (CNT, *n* = 35; EMCS, *n* = 18; MCS, *n* = 72; UWS, *n* = 49), following exclusion of five recordings containing non-finite BOLD values. Regional time series, comprising 297 samples at a repetition time of 2.0 s, were standardised over time and the instantaneous across-region mean was subtracted. An additional third-order Butterworth band-pass filter (0.01–0.20 Hz) was applied forward and backward before Hilbert-phase estimation. Nine samples were discarded from each recording boundary, leaving 279 samples per participant to avoid Hilbert transform edge artefacts.

Instantaneous phase coherence was calculated across the 4,005 unique AAL90 regional pairs:

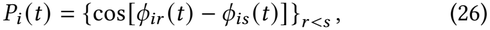

where *ϕ*_*ir*_ (*t*) denotes the Hilbert phase of region *r* in participant *i* at time *t*. All phase-coherence patterns were concatenated across participants and clustered using *K*-means for *K* = 2, …, 10, with 10 initialisations per candidate *K*, a random seed of 11 and a maximum of 260 iterations. The number of states was selected by maximising inter-pattern correlation variance (IPVC):

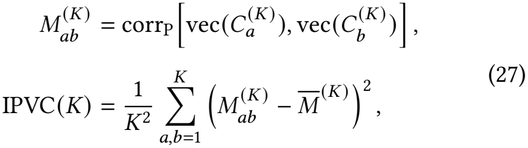

where 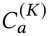 denotes the reconstructed symmetric centroid matrix with zero diagonal, and 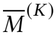 is the mean across all entries of the inter-pattern correlation matrix. The resulting five-state solution was refitted using 40 initialisations.

Only for illustrative reasons of Fig. 5a, centroids were ordered according to their Pearson correlation with the mean control structural connectivity (SC) matrix, but state identities were preserved across participants. Fractional occupancy of FC states and SC-FC coupling were subsequently calculated for *each* participant, with coupling evaluated across all 4,005 unique edges. Fractional occupancies were compared across diagnostic groups using Kruskal–Wallis tests, with Benjamini–Hochberg correction across five states. Control-versus-patient comparisons used two-sided Welch tests, corrected across three contrasts within each state, whilst MCS–UWS comparisons were corrected across five states.

Associations with simulated pharmacological responsiveness (change in PCI) were examined in 121 patients (MCS, *n* = 72; UWS, *n* = 49) using two functional measures: fractional occupancy of the highest-coupling state and normalised state-occupancy entropy,

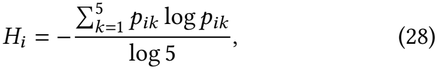

where *p*_*ik*_ denotes the fractional occupancy of state *k* in participant *i*, with 0 log 0 = 0.

Unadjusted associations with simulated PCI change between zero and maximal receptor occupancy were assessed using Spearman correlations. Each predictor was subsequently standardised across the clinical sample and entered into a separate diagnosis-adjusted ordinary least-squares regression. Within-group associations, diagnosis interactions and models additionally adjusting for baseline PCI, log-transformed positive SC strength and SC density were evaluated separately. Regression coefficients represent PCI change per predictor standard deviation, with two-sided tests and 95% confidence intervals computed using HC3 robust covariance estimates. Benjamini–Hochberg correction was applied across the two functional measures within each regression analysis family.

## Acknowledgements

B.M. would like to sincerely thank Gianluca Gaglioti for extensive conversations about the correct simulations of stimulations and the corresponding PCI algorithm, and for general communications about the theory and methods behind brain stimulation. B.M. would also like to thank Leonardo Dalla Porta for correspondence which offered much utility as a sanity check of the perturbational simulations. We, most importantly, would also like to thank the patients, their families and the control subjects for participating in our study. The authors extend their gratitude to the entire staff of the Radiodiagnostic departments at the University Hospital of Liege. We are especially thankful to the members of the Coma Science Group for their assistance with the clinical evaluations.

## Declarations

### Ethics approval and consent to participate

This study involved computational modelling based on previously acquired human neuroimaging data. No additional data acquisition or experimental intervention involving human participants was undertaken as part of this study. The original study which produced the disorders of consciousness dataset received approval from the Ethics Committee of the Faculty of Medicine at the University of Liège 2009/241.

### Data availability

The patient-specific neuroimaging data underlying this study are subject to ethical and institutional restrictions concerning the sharing of clinical data. Data are available subject to request from O.G.

### Code availability

The computational framework developed for this study, including the implementation of the whole-brain models, simulated pharmacological modulation, perturbation protocols and subsequent analyses, is available as TVBToolkit and is publicly available at https://github.com/bmilinkovic/TVBToolkit. Patient-level data are not included in this repository.

### Statement on the use of AI

Codex, run through a CLI, was used to support the building of figures through regular python scripts initially developed by B.M. for visualisation. It was not used for interpretation of results, nor development of modelling or statistical methods. Statistical analyses were run through agents but were chosen and implemented by B.M. and authorised by all coauthors. Codex Sol (Medium) in CLI was used for reporting of results and double-checking the consistency of simulation outputs to avoid incorrect reporting of model parameters, respective results, and effects. For writing, ChatGPT Sol High 6.2 was used for grammatical edits and suggestions on cutting down text to fit the word count of the projected publication venue, only. Besides that, all text was written out, in full, by B.M. and later edited, redrafted, and corrected by all coauthors. For mathematical notation, again, all was initially derived, expressed, and compiled by B.M., and ChatGPT Sol High 6.2 was used for regularising notation if inconsistencies and typos were present in the write up. All authors approved of all written expression before submission. AI tools were not used for research, or literature reviews, nor extraction of citations. However, ChatGPT Sol High 6.2 was used for cleaning up the bib items for consistency. We hold, to the highest degree, a level of transparency and constraint with the use of AI tools for research, and believe research would benefit from a precise expression of its usage, and respectively, restraint. Hence, we here offer a more detailed AI usage statement that parallels a methods subsection. We believe in the alignment of AI tools as methodological advantages for better scientific protocol, and therefore aim to align our use to serve a human-distilled version of scientific and medical progress.

### Author contributions

B.M.: Conceptualisation, Methodology, Software, Formal analysis, Investigation, Validation, Visualisation, Project administration, Writing – original draft, Writing – review and editing. N.A.: Data curation, Resources, Writing – review and editing. A.T.: Data curation, Resources, Writing – review and editing. O.G.: Data curation, Resources, Writing – review and editing. J.R.: Funding acquisition, Writing – review and editing. S.L.: Data curation, Resources, Writing – review and editing. J.A.: Data curation, Resources, Project administration, Writing – review and editing. A.D.: Conceptualisation, Supervision, Validation, Project administration, Funding acquisition, Writing – review and editing.

## Extended Data

**Extended Data Fig. 1.**
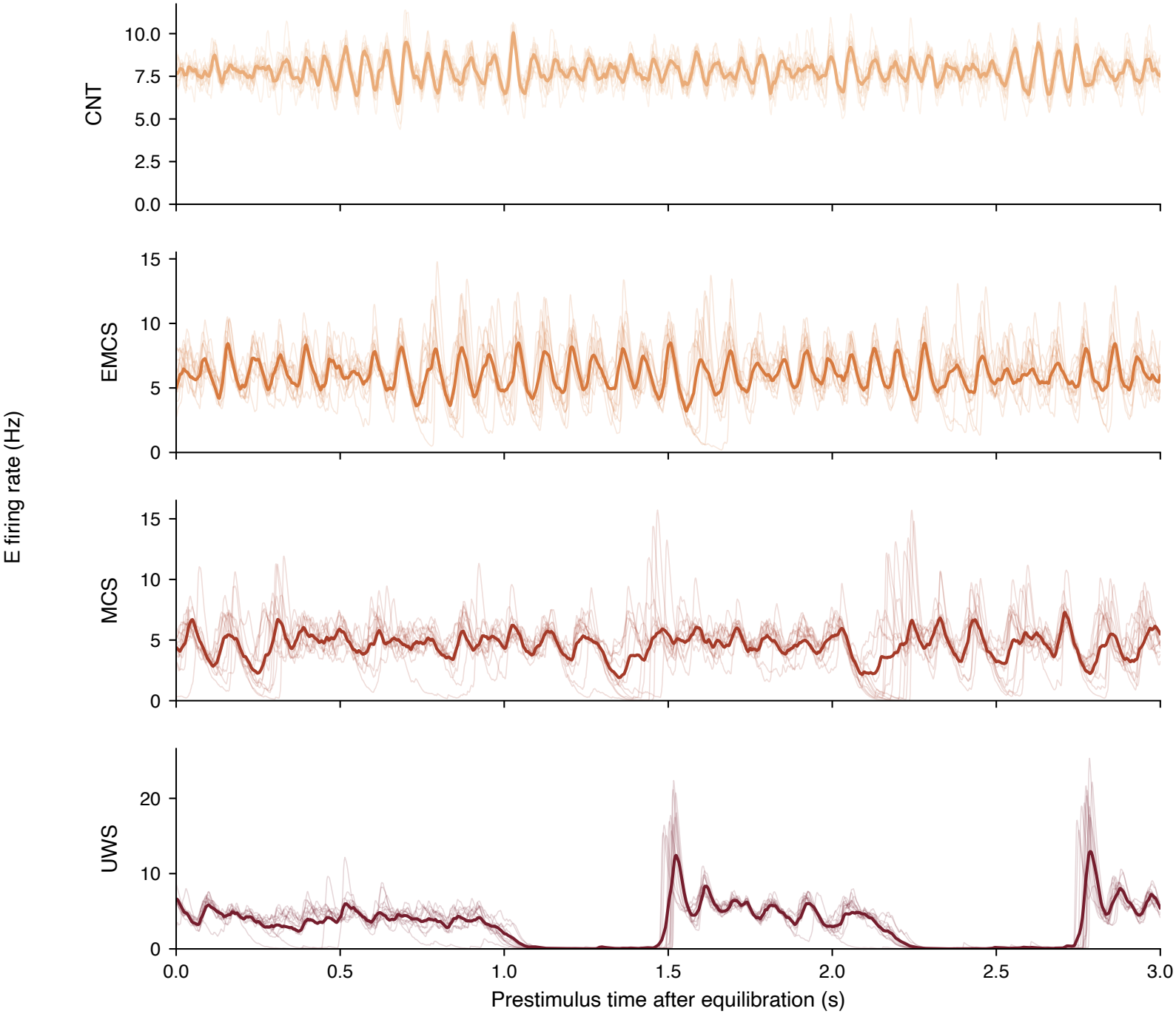
Spontaneous dynamical regimes across clinical cohorts. Zero-occupancy excitatory firing rates in one illustrative patient-derived model from each cohort (CNT, EMCS, MCS and UWS). Faint lines show activity in 12 individual AAL90 regions, and the thick line shows the mean across all 90 regions. The displayed three-second segment was recorded after equilibration and before stimulation using the model’s 1-ms temporal-averaging monitor. The traces illustrate characteristic asynchronous-irregular and UP–DOWN dynamical regimes across clinical cohorts.

**Extended Data Fig. 2.**
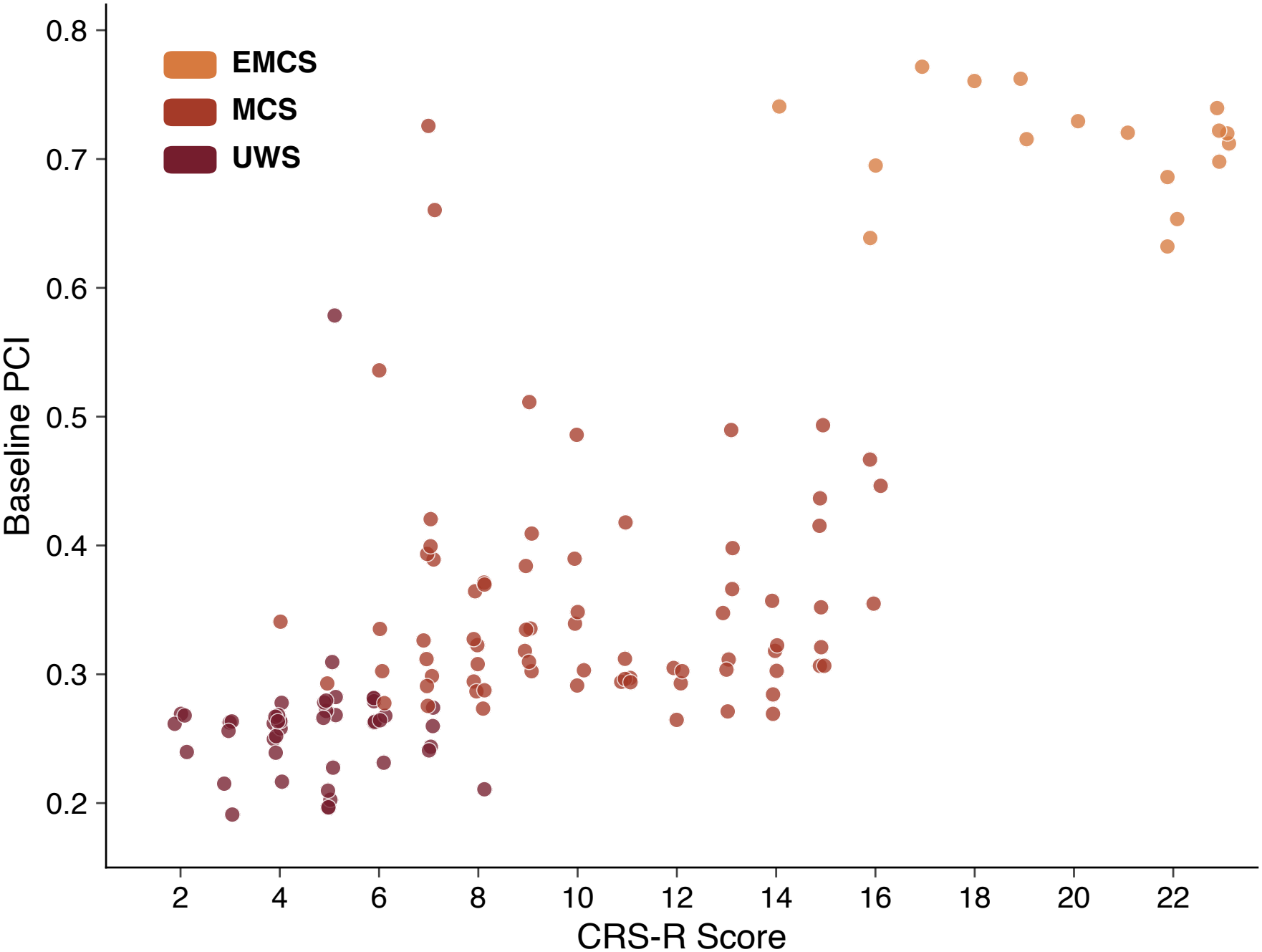
Baseline simulated PCI and clinical CRS-R score. Each point represents one patient with an available CRS-R score (50 UWS, 74 MCS, and 17 EMCS). Colours indicate diagnosis; CRS-R scores are jittered horizontally for visibility. Across all 141 patients, baseline PCI was positively associated with CRS-R score (pooled Spearman *ρ* = 0.745, *P* = 3.34 × 10^−26^).

**Extended Data Fig. 3.**
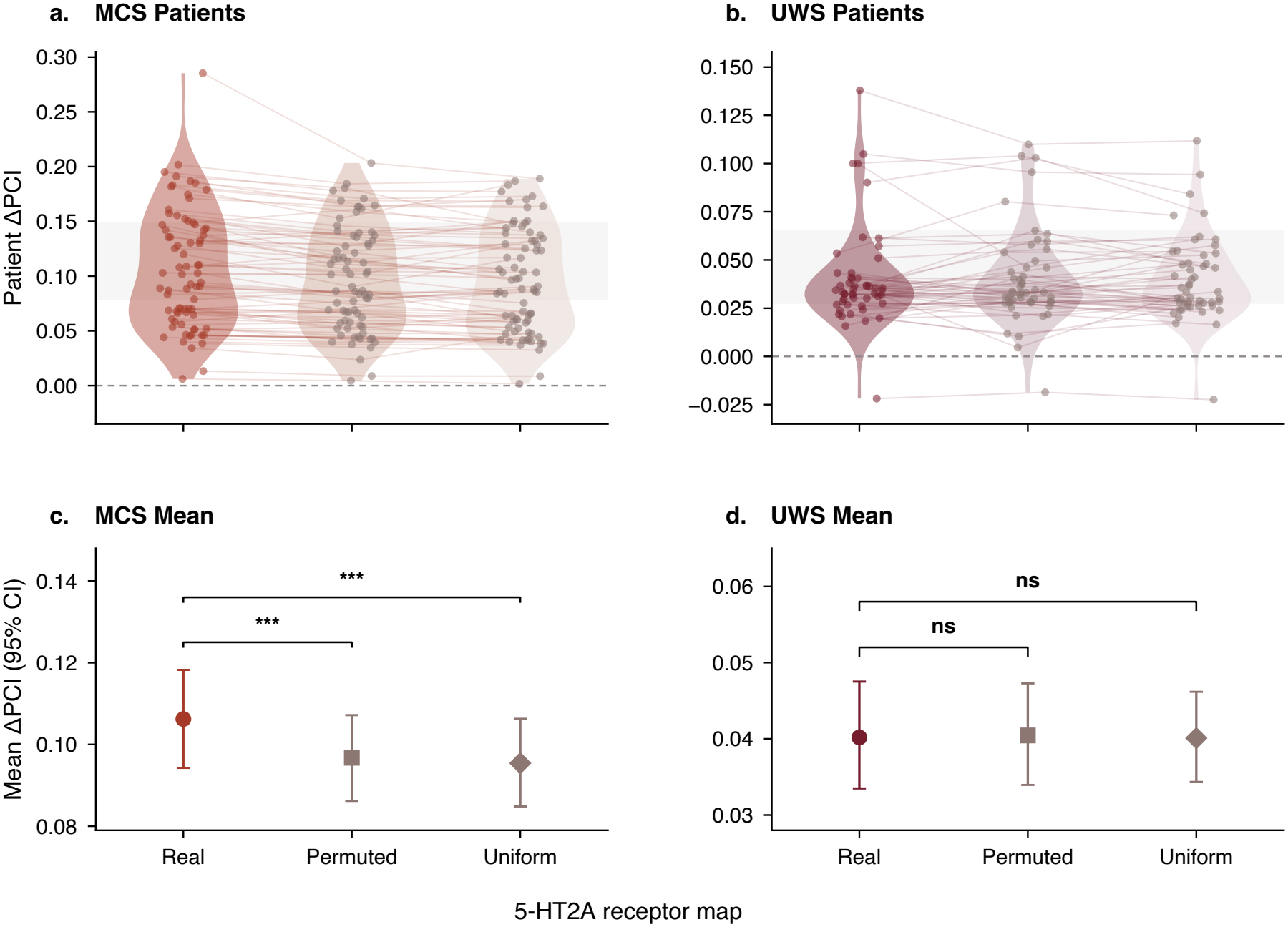
Regional 5-HT_2*A*_ receptor distribution influences simulated pharmacological responsiveness in MCS. **a,b**, Patient-level change in PCI between zero and maximal receptor occupancy (0.766) under the empirical receptor map, a fixed spatial reshuffling of its 90 regional values, and a uniform map set to their mean. Each point represents a patient’s 100-trial mean; faint lines connect observations from the same patient, and violins show the patient-level distributions. Shaded bands indicate the ranges shown in greater detail below. **c,d**, Cohort means and 95% patient-bootstrap confidence intervals for MCS (*n* = 75, *b*_*e*_ = 32 pA) and UWS (*n* = 51, *b*_*e*_ = 40 pA). Brackets denote comparisons between the empirical map and each control map using two-sided patient-paired sign-flip tests, Holm-adjusted across four comparisons (^∗∗∗^*p <* 0.001; ns, not significant). The empirical receptor distribution produced a larger PCI increase than either control in MCS, whereas no significant differences were detected in UWS.

**Extended Data Fig. 4.**
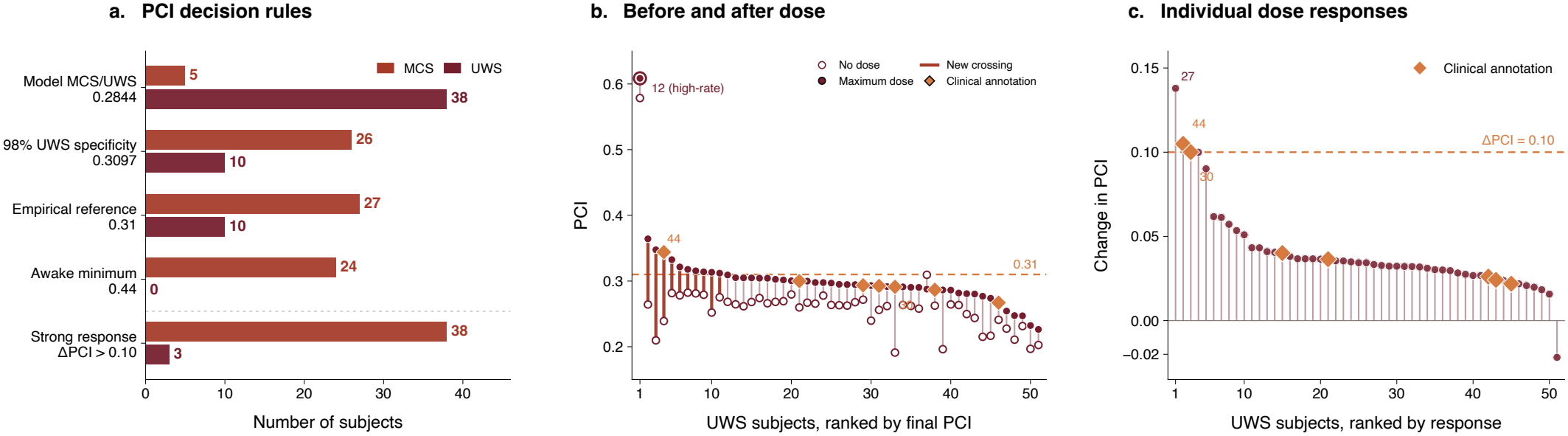
Sensitivity of simulated PCI interpretation to absolute reference values and individual response criteria. Scores represent each patient’s mean PCI_*LZ*_ across 100 trials at zero or maximal simulated 5-HT_2*A*_ occupancy (0.766). **a**, Numbers of MCS and UWS patients crossing each absolute PCI reference value between zero and maximal occupancy. The value of 0.2844 maximises baseline MCS–UWS separation within this cohort, whilst 0.3097 places at least 98% of UWS patients below the reference value at baseline. The empirical unconsciousness reference of 0.31 and the minimum alert-wake value of 0.44 are shown for context, rather than as validated thresholds for simulated firing-rate PCI. The bottom row instead reports the number of patients satisfying the baseline-relative strong-response criterion of ΔPCI *>* 0.10. **b**, Paired zero- and maximal-occupancy PCI scores for all 51 UWS patients, ordered by maximal-occupancy PCI. Highlighted connecting lines identify new crossings of 0.31; diamonds indicate patients with independent clinical findings suggestive of potential covert consciousness. The circled patient labelled 12 is a high-rate outlier. **c**, The same UWS patients ordered by individual PCI change. The dashed line marks ΔPCI = 0.10; three patients exceed this criterion, two of whom have independent clinical annotations. Patient labels show the final two digits of their study codes.

**Extended Data Fig. 5.**
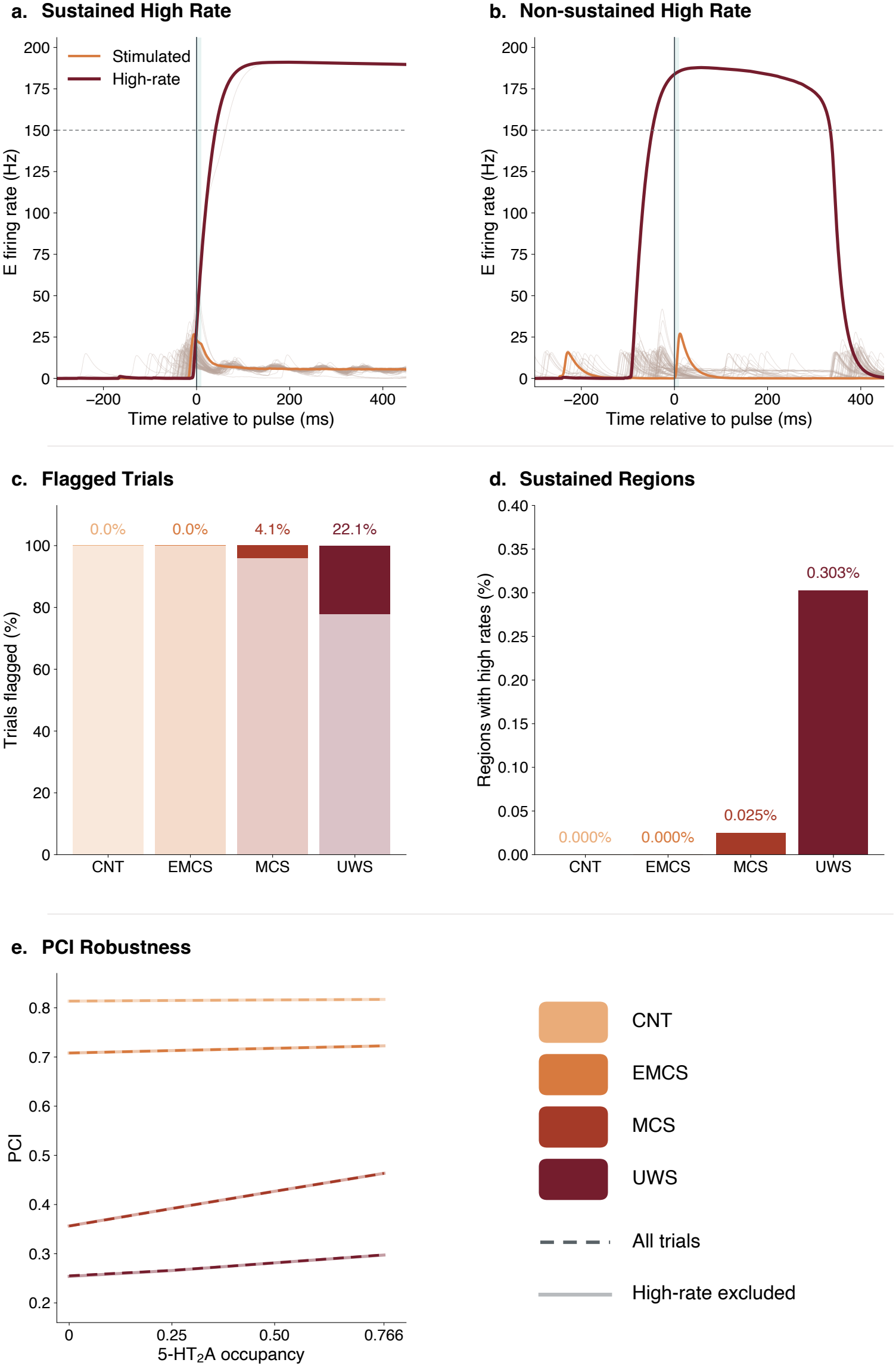
High-rate attractor states and robustness of perturbational complexity to trial exclusion. a,b, Excitatory firing rates across all 90 regions in illustrative saved recordings. Burgundy highlights a region exhibiting high-rate activity, whilst orange marks the stimulated region. The dashed horizontal line indicates 150 Hz. In **a**, the high-rate state persists after stimulation; in **b**, the high-rate episode begins before stimulation and subsequently subsides. **c**, Percentage of trials flagged across the full simulation cohort when any regional excitatory or inhibitory firing rate exceeded 150 Hz after the 2-s equilibration period. Flagged trials include both transient and sustained high-rate episodes. **d**, Percentage of regional excitatory traces exhibiting sustained high-rate episodes, defined as at least 150 ms continuously above 150 Hz within the first 300 ms following stimulation. These percentages were estimated from a separate set of saved regional recordings rather than the full simulation bank. **e**, Mean PCI_*LZ*_ across receptor occupancy conditions before and after exclusion of flagged trials, evaluated using identical sets of patients at each occupancy. The diagnostic-group ordering and occupancy-dependent increases in perturbational complexity persisted following trial exclusion.

**Extended Data Table 1.**
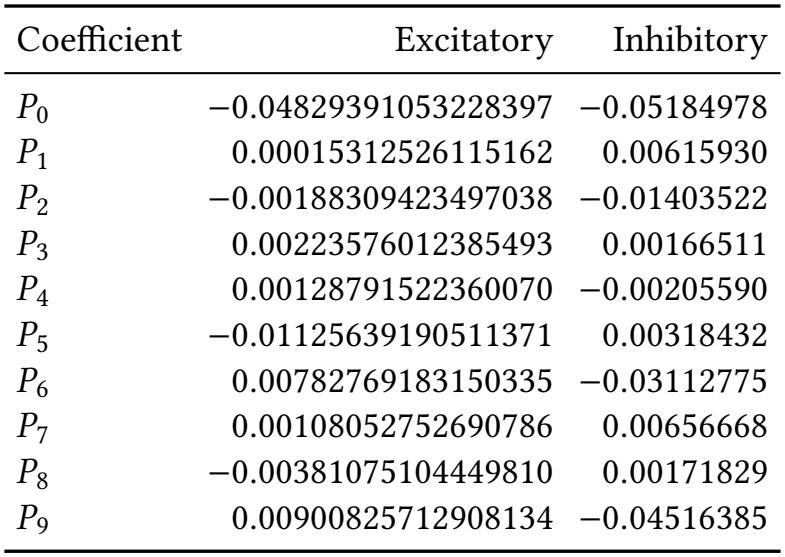
Coefficient vectors for the excitatory and inhibitory AdEx mean-field transfer functions.

| Coefficient | Excitatory | Inhibitory |
|---|---|---|
| *P*<sub>0</sub> | −0.04829391053228397 | −0.05184978 |
| *P*<sub>1</sub> | 0.00015312526115162 | 0.00615930 |
| *P*<sub>2</sub> | −0.00188309423497038 | −0.01403522 |
| *P*<sub>3</sub> | 0.00223576012385493 | 0.00166511 |
| *P*<sub>4</sub> | 0.00128791522360070 | −0.00205590 |
| *P*<sub>5</sub> | −0.01125639190511371 | 0.00318432 |
| *P*<sub>6</sub> | 0.00782769183150335 | −0.03112775 |
| *P*<sub>7</sub> | 0.00108052752690786 | 0.00656668 |
| *P*<sub>8</sub> | −0.00381075104449810 | 0.00171829 |
| *P*<sub>9</sub> | 0.00900825712908134 | −0.04516385 |

**Extended Data Table 2.** Patient cohort, structural connectivity and first-order AdEx whole-brain model parameters. Structural connections and conduction delays are participant-specific; local AdEx parameters are fixed within diagnostic groups unless otherwise indicated. Internal rates are in kHz; reported rates are in Hz.

| Variable | Description | Simulation value |
|---|---|---|
| **Cohort and structural network** |  |  |
| *N*<sub>subj</sub> | Included participants (coma excluded) | 179: CNT 35, EMCS 18, MCS 75, UWS 51 |
| *N*<sub>reg</sub> | AAL90 regions | 90 |
| *W*<sub>*ij*</sub><sup>(*s*)</sup> | Structural connection strengths | Inverse-node-volume SIFT2 weights |
| *c* | Common divisor (largest control edge) | 122.63607788085938 |
| *C*<sub>*ij*</sub><sup>(*s*)</sup> | Model connectivity (no row/column scaling or Laplacian transformation) | *W*<sub>*ij*</sub><sup>(*s*)</sup>/*c* |
| *ℓ*<sub>*ij*</sub><sup>(*s*)</sup>, *v* | Tract lengths and conduction velocity | Supplied lengths; 4 m/s |
| *G* | TVB linear coupling gain | 0.3 |
| **Regional model and recurrent network** |  |  |
| Model order | Excitatory/inhibitory rates and adaptation; no covariance states | First-order AdEx with split *g*<sub>*K*</sub>/*g*<sub>Na</sub> leak |
| *T* | Population-rate relaxation time constant | 20 ms |
| *N*<sub>tot</sub>, *g* | Cells per local model and inhibitory fraction | 10,000; 0.2 |
| *p*<sub>*e*</sub>, *p*<sub>*i*</sub> | Recurrent connection probabilities | 0.05, 0.05 |
| *K*<sub>ext,*e*</sub>, *K*<sub>ext,*i*</sub> | External excitatory/inhibitory contact counts | 400, 0 |
| **Membrane and synaptic biophysics** |  |  |
| *C*<sub>*m*</sub>, *g*<sub>*L*</sub> | Membrane capacitance and baseline total leak conductance | 200 pF; 10 nS |
| *E*<sub>*L*,*e*</sub>, *E*<sub>*L*,*i*</sub> | Effective baseline leak potentials (E/I) | −62, −65 mV |
| *E*<sub>*K*</sub>, *E*<sub>Na</sub> | Potassium and sodium leak reversal potentials | −90, +50 mV |
| *g*<sub>*K*,*e*</sub>, *g*<sub>Na,*e*</sub> | Excitatory baseline split-leak conductances | 8, 2 nS |
| *g*<sub>*K*,*i*</sub>, *g*<sub>Na,*i*</sub> | Inhibitory baseline split-leak conductances | 8.214286, 1.785714 nS |
| *E*<sub>*e*</sub>, *E*<sub>*i*</sub> | Excitatory and inhibitory synaptic reversal potentials | 0, −80 mV |
| *Q*<sub>*e*</sub>, *Q*<sub>*i*</sub>, *Q*<sub>*i*→*e*</sub> | Excitatory, inhibitory and I-to-E quantal conductances | 1.5, 5, 5 nS |
| *τ*<sub>*e*</sub>, *τ*<sub>*i*</sub> | Excitatory and inhibitory synaptic decay times | 5, 5 ms |
| **Adaptation and initial conditions** |  |  |
| *a*<sub>*e*</sub>, *a*<sub>*i*</sub>, *b*<sub>*i*</sub> | E/I subthreshold adaptation and inhibitory spike-triggered adaptation | 0, 0 nS; 0 pA |
| *b*<sub>*e*</sub> | Excitatory spike-triggered adaptation by diagnostic group | CNT 5; EMCS 15; MCS 32; UWS 40 pA |
| *τ*<sub>*w*,*e*</sub>, *τ*<sub>*w*,*i*</sub> | Adaptation time constants | 500, 500 ms |
| (*E*<sub>0</sub>, *I*<sub>0</sub>, *W*<sub>*e*,0</sub>, *W*<sub>*i*,0</sub>) | Initial regional rates and adaptation currents | (5 Hz, 12 Hz, 50 pA, 0 pA) |

**Extended Data Table 3.**
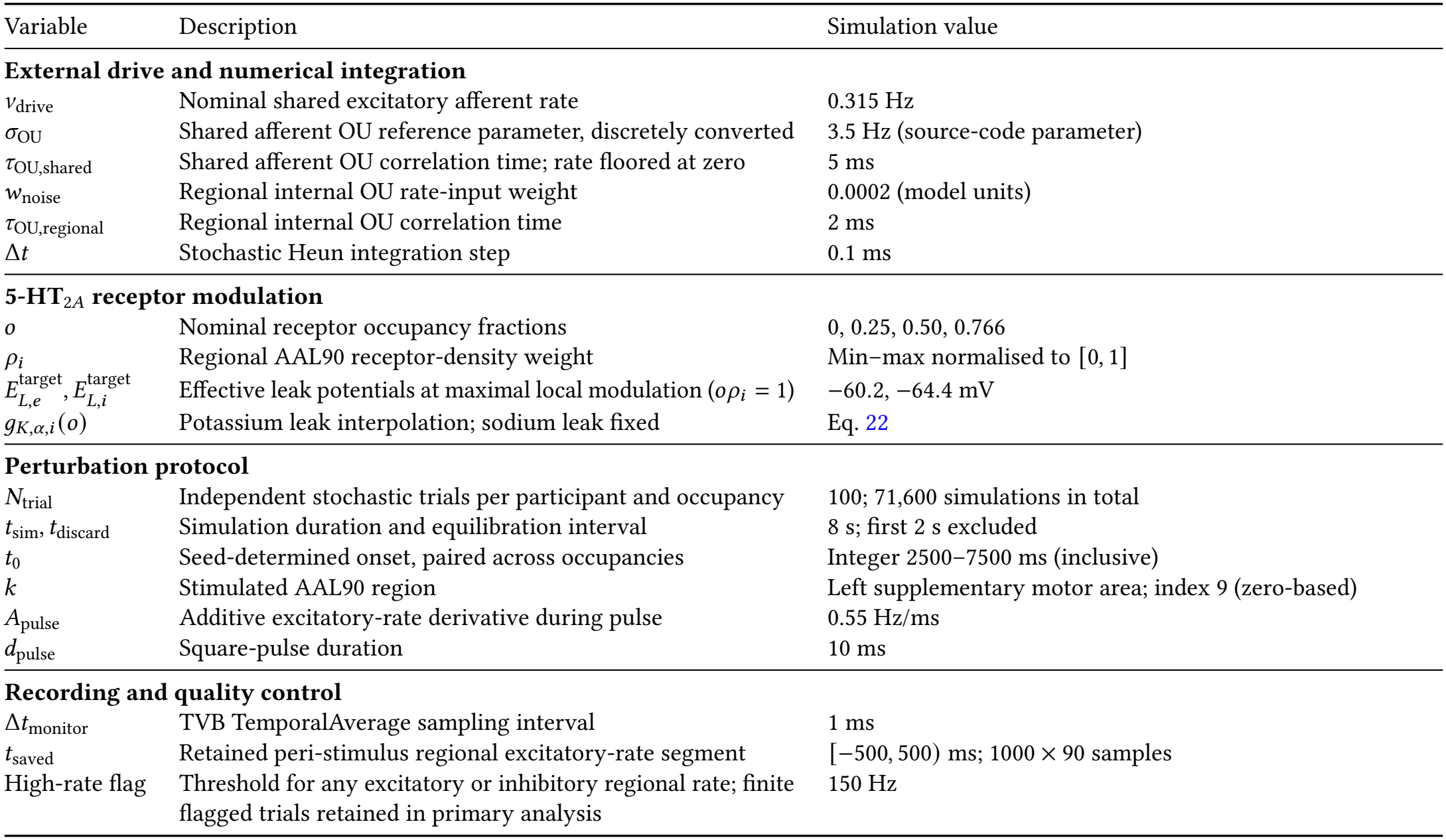
External drive, serotonergic modulation, stimulation and recording parameters for the first-order AdEx whole-brain simulations. Occupancy conditions were applied to every participant, with stochastic seeds and stimulation onsets paired across conditions. Internal rates were in kHz; reported rates are in Hz.

| Variable | Description | Simulation value |
|---|---|---|
| **External drive and numerical integration** |  |  |
| *ν*<sub>drive</sub> | Nominal shared excitatory afferent rate | 0.315 Hz |
| *σ*<sub>OU</sub> | Shared afferent OU reference parameter, discretely converted | 3.5 Hz (source-code parameter) |
| *τ*<sub>OU,shared</sub> | Shared afferent OU correlation time; rate floored at zero | 5 ms |
| *w*<sub>noise</sub> | Regional internal OU rate-input weight | 0.0002 (model units) |
| *τ*<sub>OU,regional</sub> | Regional internal OU correlation time | 2 ms |
| Δ*t* | Stochastic Heun integration step | 0.1 ms |
| **5-HT**<sub>2*A*</sub> **receptor modulation** |  |  |
| *o* | Nominal receptor occupancy fractions | 0, 0.25, 0.50, 0.766 |
| *ρ*<sub>*i*</sub> | Regional AAL90 receptor-density weight | Min–max normalised to [0, 1] |
| *E*<sub>*L,e*</sub><sup>target</sup>, *E*<sub>*L,i*</sub><sup>target</sup> | Effective leak potentials at maximal local modulation (*oρ*<sub>*i*</sub> = 1) | −60.2, −64.4 mV |
| *g*<sub>*K,α,i*</sub>(*o*) | Potassium leak interpolation; sodium leak fixed | Eq. 22 |
| **Perturbation protocol** |  |  |
| *N*<sub>trial</sub> | Independent stochastic trials per participant and occupancy | 100; 71,600 simulations in total |
| *t*<sub>sim</sub>, *t*<sub>discard</sub> | Simulation duration and equilibration interval | 8 s; first 2 s excluded |
| *t*<sub>0</sub> | Seed-determined onset, paired across occupancies | Integer 2500–7500 ms (inclusive) |
| *k* | Stimulated AAL90 region | Left supplementary motor area; index 9 (zero-based) |
| *A*<sub>pulse</sub> | Additive excitatory-rate derivative during pulse | 0.55 Hz/ms |
| *d*<sub>pulse</sub> | Square-pulse duration | 10 ms |
| **Recording and quality control** |  |  |
| Δ*t*<sub>monitor</sub> | TVB TemporalAverage sampling interval | 1 ms |
| *t*<sub>saved</sub> | Retained peri-stimulus regional excitatory-rate segment | [−500, 500) ms; 1000 × 90 samples |
| High-rate flag | Threshold for any excitatory or inhibitory regional rate; finite flagged trials retained in primary analysis | 150 Hz |

**Extended Data Table 4.** Individual clinical characteristics of patients included in the whole-brain modelling cohort. Patients are grouped by diagnostic category and sedation status during MRI acquisition. CRS-R, Coma Recovery Scale–Revised; GOSE, Glasgow Outcome Scale–Extended, assessed six months after MRI; MCS− and MCS+, minimally conscious state without and with language-related behaviours, respectively. Aetiologies were standardised as traumatic brain injury (TBI), hypoxic-ischaemic injury (explicit anoxia or cardiac/cardiorespiratory arrest), vascular/haemorrhagic injury (including stroke, recorded vascular aetiologies and haematomas without documented trauma), other non-traumatic injury, and mixed traumatic/non-traumatic injury (TBI with anoxic injury or cardiac arrest).

| Patient | Sex | Age (y) | Injury to<br>MRI (d) | Aetiology | CRS-R<br>Total score | MCS<br>subtype | GOSE<br>(6 mo) | Sedation |
|---|---|---|---|---|---|---|---|---|
| **UWS (n=51)** |  |  |  |  |  |  |  |  |
| *Not sedated (n=29)* |  |  |  |  |  |  |  |  |
| u01 | F | 44 | 8 | Other non-traumatic | 2 | NA | NA | Not sedated |
| u02 | M | 81 | 26 | Vascular/haemorrhagic | 2 | NA | 1 | Not sedated |
| u03 | F | 48 | 8 | TBI | 2 | NA | NA | Not sedated |
| u04 | M | 43 | 27 | Hypoxic-ischaemic | 4 | NA | NA | Not sedated |
| u05 | M | 57 | 24 | TBI | 4 | NA | 5 | Not sedated |
| u10 | M | 48 | 2884 | Hypoxic-ischaemic | 6 | NA | NA | Not sedated |
| u11 | M | 59 | 39 | TBI | 4 | NA | 2 | Not sedated |
| u12 | M | 40 | 732 | Hypoxic-ischaemic | 5 | NA | 2 | Not sedated |
| u13 | M | 23 | 101 | TBI | 4 | NA | 1 | Not sedated |
| u14 | F | 34 | 34 | Hypoxic-ischaemic | 3 | NA | 1 | Not sedated |
| u15 | M | 16 | 615 | Mixed traumatic/non-traumatic | 6 | NA | NA | Not sedated |
| u16 | M | 46 | 41 | Hypoxic-ischaemic | 4 | NA | 1 | Not sedated |
| u17 | M | 67 | 31 | Hypoxic-ischaemic | 2 | NA | 1 | Not sedated |
| u18 | F | 68 | 61 | Hypoxic-ischaemic | 5 | NA | 2 | Not sedated |
| u19 | M | 65 | 222 | TBI | 8 | NA | 1 | Not sedated |
| u20 | M | 56 | 169 | Hypoxic-ischaemic | 5 | NA | NA | Not sedated |
| u21 | M | 38 | 65 | Other non-traumatic | 4 | NA | NA | Not sedated |
| u22 | F | 50 | 190 | Hypoxic-ischaemic | 6 | NA | 1 | Not sedated |
| u23 | M | 52 | 312 | TBI | 6 | NA | NA | Not sedated |
| u24 | M | 73 | 92 | Hypoxic-ischaemic | 6 | NA | 1 | Not sedated |
| u25 | M | 66 | 43 | Vascular/haemorrhagic | 7 | NA | 1 | Not sedated |
| u26 | F | 60 | 309 | Hypoxic-ischaemic | 3 | NA | NA | Not sedated |
| u27 | F | 39 | 1653 | Hypoxic-ischaemic | 5 | NA | NA | Not sedated |
| u28 | M | 29 | 72 | Hypoxic-ischaemic | 5 | NA | 2 | Not sedated |
| u29 | M | 30 | 2014 | TBI | 4 | NA | NA | Not sedated |
| u30 | F | 49 | 38 | Hypoxic-ischaemic | 3 | NA | 1 | Not sedated |
| u31 | M | 43 | 30 | Hypoxic-ischaemic | 5 | NA | 1 | Not sedated |
| u32 | F | 48 | 129 | Hypoxic-ischaemic | 4 | NA | 1 | Not sedated |
| u33 | F | 39 | 340 | Hypoxic-ischaemic | 5 | NA | NA | Not sedated |
| *Sedated (n=22)* |  |  |  |  |  |  |  |  |
| u06 | M | 66 | 24 | Vascular/haemorrhagic | 4 | NA | 1 | Sedated |
| u07 | F | 53 | 20 | Other non-traumatic | 5 | NA | 1 | Sedated |
| u08 | M | 68 | 18 | Hypoxic-ischaemic | 5 | NA | 1 | Sedated |
| u09 | F | 83 | 11 | TBI | NA | NA | 1 | Sedated |
| u34 | M | 35 | 6951 | Other non-traumatic | 7 | NA | NA | Sedated |
| u35 | M | 55 | 59 | Hypoxic-ischaemic | 4 | NA | 1 | Sedated |
| u36 | F | 57 | 714 | Hypoxic-ischaemic | 6 | NA | NA | Sedated |
| u37 | F | 25 | 235 | TBI | 4 | NA | 1 | Sedated |
| u38 | M | 21 | 196 | TBI | 7 | NA | NA | Sedated |
| u39 | M | 54 | 561 | Hypoxic-ischaemic | 5 | NA | NA | Sedated |
| u40 | M | 31 | 1451 | TBI | 7 | NA | NA | Sedated |
| u41 | F | 44 | 101 | Other non-traumatic | 6 | NA | 1 | Sedated |
| u42 | M | 53 | 51 | Other non-traumatic | 5 | NA | 1 | Sedated |
| u43 | M | 20 | 31 | TBI | 6 | NA | NA | Sedated |
| u44 | M | 41 | 447 | TBI | 4 | NA | NA | Sedated |
| u45 | M | 47 | 52 | Other non-traumatic | 5 | NA | 2 | Sedated |
| u46 | F | 47 | 58 | Hypoxic-ischaemic | 3 | NA | NA | Sedated |
| u47 | M | 25 | 19 | Hypoxic-ischaemic | 3 | NA | 1 | Sedated |
| u48 | M | 51 | 46 | Hypoxic-ischaemic | 4 | NA | NA | Sedated |
| u49 | M | 25 | 486 | TBI | 5 | NA | NA | Sedated |
| u50 | M | 32 | 5384 | Hypoxic-ischaemic | 4 | NA | NA | Sedated |
| u51 | F | 69 | 332 | Other non-traumatic | 4 | NA | NA | Sedated |
| **MCS (n=75)** |  |  |  |  |  |  |  |  |
| *Not sedated (n=29)* |  |  |  |  |  |  |  |  |
| m01 | M | 62 | 13 | Vascular/haemorrhagic | 7 | − | 1 | Not sedated |
| m02 | M | 55 | 19 | Vascular/haemorrhagic | 8 | + | 3 | Not sedated |
| m03 | F | 73 | 18 | Vascular/haemorrhagic | 6 | + | NA | Not sedated |
| m04 | M | 51 | 20 | Other non-traumatic | 15 | + | 4 | Not sedated |
| m05 | M | 24 | 21 | TBI | 8 | − | NA | Not sedated |
| m10 | F | 34 | 3034 | TBI | 12 | + | NA | Not sedated |
| m11 | F | 70 | 30 | Other non-traumatic | 13 | + | 2 | Not sedated |
| m12 | M | 26 | 2128 | TBI | 9 | + | NA | Not sedated |
| m13 | F | 67 | 288 | Vascular/haemorrhagic | 7 | + | NA | Not sedated |
| m14 | F | 71 | 279 | Vascular/haemorrhagic | 11 | + | NA | Not sedated |
| m15 | M | 25 | 314 | Mixed traumatic/non-traumatic | 7 | + | NA | Not sedated |
| m16 | F | 67 | 102 | Vascular/haemorrhagic | 9 | + | 1 | Not sedated |
| m17 | M | 22 | 429 | Vascular/haemorrhagic | 11 | + | 3 | Not sedated |
| m18 | F | 39 | 1294 | TBI | 8 | − | 2 | Not sedated |
| m19 | M | 32 | 1191 | TBI | 11 | + | NA | Not sedated |
| m20 | M | 66 | 45 | TBI | 9 | + | 4 | Not sedated |
| m21 | M | 64 | 28 | TBI | 8 | + | 1 | Not sedated |
| m22 | M | 27 | 520 | TBI | 9 | − | NA | Not sedated |
| m23 | M | 38 | 1854 | Vascular/haemorrhagic | 10 | + | 3 | Not sedated |
| m24 | M | 30 | 478 | TBI | 13 | + | NA | Not sedated |
| m25 | M | 57 | 396 | Hypoxic-ischaemic | 7 | + | NA | Not sedated |
| m26 | M | 30 | 407 | TBI | 5 | − | 1 | Not sedated |
| m27 | F | 30 | 2733 | TBI | 8 | + | NA | Not sedated |
| m28 | F | 45 | 242 | Vascular/haemorrhagic | 7 | + | 1 | Not sedated |
| m29 | M | 67 | 25 | TBI | 8 | + | NA | Not sedated |
| m30 | M | 34 | 1331 | TBI | 7 | + | NA | Not sedated |
| m31 | M | 73 | 35 | TBI | 4 | − | 1 | Not sedated |
| m32 | M | 23 | 645 | TBI | 10 | + | 2 | Not sedated |
| m33 | M | 65 | 674 | TBI | 7 | + | NA | Not sedated |
| *Sedated (n=46)* |  |  |  |  |  |  |  |  |
| m06 | M | 63 | 18 | Other non-traumatic | 15 | + | 1 | Sedated |
| m07 | M | 46 | 22 | TBI | 9 | − | NA | Sedated |
| m08 | F | 43 | 19 | Vascular/haemorrhagic | 15 | + | NA | Sedated |
| m09 | F | 55 | 14 | TBI | 12 | + | 1 | Sedated |
| m34 | M | 19 | 432 | Hypoxic-ischaemic | 8 | + | NA | Sedated |
| m35 | M | 27 | 1548 | Mixed traumatic/non-traumatic | 9 | + | NA | Sedated |
| m36 | M | 32 | 561 | TBI | 11 | + | NA | Sedated |
| m37 | M | 24 | 326 | TBI | 10 | − | NA | Sedated |
| m38 | M | 33 | 1188 | Hypoxic-ischaemic | 13 | + | 3 | Sedated |
| m39 | F | 71 | 73 | Hypoxic-ischaemic | NA | − | 1 | Sedated |
| m40 | M | 48 | 51 | Hypoxic-ischaemic | 14 | + | NA | Sedated |
| m41 | M | 20 | 393 | TBI | 14 | + | NA | Sedated |
| m42 | F | 50 | 232 | TBI | 7 | − | 3 | Sedated |
| m43 | F | 45 | 231 | Hypoxic-ischaemic | 8 | − | NA | Sedated |
| m44 | M | 58 | 776 | Vascular/haemorrhagic | 6 | + | 2 | Sedated |
| m45 | F | 47 | 209 | Hypoxic-ischaemic | 7 | + | NA | Sedated |
| m46 | F | 32 | 212 | TBI | 13 | + | NA | Sedated |
| m47 | F | 38 | 37 | Vascular/haemorrhagic | 10 | + | 3 | Sedated |
| m48 | F | 42 | 226 | Vascular/haemorrhagic | 7 | − | NA | Sedated |
| m49 | F | 74 | 50 | Vascular/haemorrhagic | 12 | + | 1 | Sedated |
| m50 | M | 38 | 206 | Hypoxic-ischaemic | 6 | + | NA | Sedated |
| m51 | M | 56 | 186 | Hypoxic-ischaemic | 8 | − | 1 | Sedated |
| m52 | M | 25 | 533 | TBI | 11 | + | 3 | Sedated |
| m53 | F | 31 | 145 | TBI | 9 | + | 3 | Sedated |
| m54 | F | 19 | 1337 | TBI | 10 | − | NA | Sedated |
| m55 | M | 24 | 37 | TBI | 9 | + | 3 | Sedated |
| m56 | F | 45 | 353 | Vascular/haemorrhagic | 7 | + | NA | Sedated |
| m57 | M | 29 | 409 | Hypoxic-ischaemic | 15 | + | NA | Sedated |
| m58 | M | 46 | 1383 | TBI | 10 | + | NA | Sedated |
| m59 | F | 66 | 322 | Other non-traumatic | 15 | + | 3 | Sedated |
| m60 | F | 55 | 202 | TBI | 16 | + | NA | Sedated |
| m61 | F | 25 | 752 | TBI | 11 | + | 3 | Sedated |
| m62 | M | 22 | 2977 | TBI | 13 | − | 3 | Sedated |
| m63 | M | 51 | 1463 | Hypoxic-ischaemic | 14 | + | 3 | Sedated |
| m64 | F | 54 | 339 | Other non-traumatic | 16 | + | NA | Sedated |
| m65 | M | 39 | 256 | Vascular/haemorrhagic | 16 | + | NA | Sedated |
| m66 | M | 37 | 333 | TBI | 14 | + | NA | Sedated |
| m67 | M | 30 | 3342 | TBI | 13 | + | NA | Sedated |
| m68 | F | 43 | 104 | Vascular/haemorrhagic | 6 | + | NA | Sedated |
| m69 | F | 56 | 4322 | TBI | 15 | + | 3 | Sedated |
| m70 | M | 38 | 4555 | Hypoxic-ischaemic | 12 | − | NA | Sedated |
| m71 | F | 31 | 4686 | TBI | 14 | + | NA | Sedated |
| m72 | F | 69 | 315 | Vascular/haemorrhagic | 14 | + | NA | Sedated |
| m73 | M | 45 | 652 | TBI | 15 | − | NA | Sedated |
| m74 | F | 55 | 180 | Hypoxic-ischaemic | 8 | − | NA | Sedated |
| m75 | M | 24 | 2691 | Mixed traumatic/non-traumatic | 13 | + | 2 | Sedated |
| **EMCS (n=18)** |  |  |  |  |  |  |  |  |
| *Not sedated (n=7)* |  |  |  |  |  |  |  |  |
| e01 | M | 47 | 25 | TBI | 14 | NA | 4 | Not sedated |
| e02 | M | 19 | 18 | Hypoxic-ischaemic | NA | NA | NA | Not sedated |
| e03 | M | 32 | 881 | TBI | 23 | NA | NA | Not sedated |
| e04 | M | 30 | 149 | Vascular/haemorrhagic | 22 | NA | NA | Not sedated |
| e05 | F | 43 | 143 | Vascular/haemorrhagic | 16 | NA | NA | Not sedated |
| e06 | M | 30 | 400 | Mixed traumatic/non-traumatic | 17 | NA | 3 | Not sedated |
| e07 | M | 24 | 33 | TBI | 18 | NA | 4 | Not sedated |
| *Sedated (n=11)* |  |  |  |  |  |  |  |  |
| e08 | M | 44 | 298 | TBI | 21 | NA | NA | Sedated |
| e09 | M | 48 | 435 | TBI | 19 | NA | NA | Sedated |
| e10 | F | 34 | 388 | TBI | 23 | NA | NA | Sedated |
| e11 | M | 19 | 695 | TBI | 19 | NA | 3 | Sedated |
| e12 | F | 37 | 269 | Hypoxic-ischaemic | 23 | NA | NA | Sedated |
| e13 | F | 36 | 2106 | TBI | 23 | NA | 3 | Sedated |
| e14 | M | 24 | 421 | TBI | 23 | NA | NA | Sedated |
| e15 | M | 41 | 7394 | TBI | 16 | NA | NA | Sedated |
| e16 | F | 16 | 91 | Vascular/haemorrhagic | 22 | NA | NA | Sedated |
| e17 | F | 28 | 2375 | TBI | 20 | NA | NA | Sedated |
| e18 | M | 48 | 3246 | TBI | 22 | NA | NA | Sedated |

**Extended Data Table 5.** Clinical characteristics of the 144 modelled patients. Values are derived from matched patient records. Aetiologies use the same five standardised categories as Extended Data Table 4. Percentages use the diagnostic-group denominator unless explicitly stated as a percentage of observed GOSE scores. CRS-R, Coma Recovery Scale–Revised; GOSE, Glasgow Outcome Scale–Extended; IQR, interquartile range; SD, standard deviation.

| Characteristic | All patients | UWS | MCS | EMCS |
|---|---|---|---|---|
| **Demographics** |  |  |  |  |
| Patients, n | 144 | 51 | 75 | 18 |
| Age at MRI, years, mean ± SD | 44.1 ± 16.2 | 47.8 ± 16.0 | 44.1 ± 16.4 | 33.8 ± 10.5 |
| Female, n (%) | 54 (37.5%) | 17 (33.3%) | 31 (41.3%) | 6 (33.3%) |
| Male, n (%) | 90 (62.5%) | 34 (66.7%) | 44 (58.7%) | 12 (66.7%) |
| **Aetiology** |  |  |  |  |
| TBI, n (%) | 62 (43.1%) | 14 (27.5%) | 36 (48.0%) | 12 (66.7%) |
| Hypoxic-ischaemic, n (%) | 40 (27.8%) | 25 (49.0%) | 13 (17.3%) | 2 (11.1%) |
| Vascular/haemorrhagic, n (%) | 24 (16.7%) | 3 (5.9%) | 18 (24.0%) | 3 (16.7%) |
| Other non-traumatic, n (%) | 13 (9.0%) | 8 (15.7%) | 5 (6.7%) | 0 (0.0%) |
| Mixed traumatic/non-traumatic, n (%) | 5 (3.5%) | 1 (2.0%) | 3 (4.0%) | 1 (5.6%) |
| **Clinical characteristics** |  |  |  |  |
| Time since injury, months, median [IQR] | 7.8 [1.5–21.2] | 2.4 [1.1–11.0] | 10.6 [2.9–25.1] | 12.9 [4.7–27.4] |
| Sedated at MRI, n (%) | 79 (54.9%) | 22 (43.1%) | 46 (61.3%) | 11 (61.1%) |
| CRS-R Total score available, n (%) | 141 (97.9%) | 50 (98.0%) | 74 (98.7%) | 17 (94.4%) |
| CRS-R Total score, median [IQR] | 8.0 [5.0–13.0] | 5.0 [4.0–5.8] | 10.0 [8.0–13.0] | 21.0 [18.0–23.0] |
| MCS+, n (%) | NA | NA | 57 (76.0%) | NA |
| MCS−, n (%) | NA | NA | 18 (24.0%) | NA |
| **GOSE at 6 months** |  |  |  |  |
| GOSE available, n (%) | 64 (44.4%) | 27 (52.9%) | 32 (42.7%) | 5 (27.8%) |
| GOSE, median [IQR] of observed | 1.5 [1.0–3.0] | 1.0 [1.0–1.0] | 2.5 [1.0–3.0] | 3.0 [3.0–4.0] |
| GOSE 1–2, n (%) of observed | 42 (65.6%) | 26 (96.3%) | 16 (50.0%) | 0 (0.0%) |
| GOSE 3–8, n (%) of observed | 22 (34.4%) | 1 (3.7%) | 16 (50.0%) | 5 (100.0%) |

